# Limits of colour normalisation for naturally faded archival slides revealed by restaining the same sections

**DOI:** 10.64898/2026.12.11.773449

**Authors:** Binghao Chai, Talisa Mistry, Dahmane Oukrif, Daniella Baruch, Fatine Oumlil, Jianan Chen, Adrienne M. Flanagan, Manuel Rodriguez-Justo, Craig A. Glastonbury, Adam P. Levine

## Abstract

Pathology archives hold decades of haematoxylin and eosin (H&E)-stained slides. These slides are a growing resource for artificial intelligence (AI), but their colour fades and changes with age, enough to alter pathologists’ diagnoses. Colour normalisation, which recolours every image to a standard colour appearance before AI analysis, has long been used to even out colour differences between slides. Whether a recoloured faded image reflects the same section freshly restained, by visual inspection or for AI, remains untested. Here we present FadeBench, a benchmarking framework that tests this against the same sections destained and restained, and apply it to 97 faded archival H&E sections. We tested five colour normalisation methods, three classical and two generative AI-based, each aiming at a standard colour appearance derived from other restained slides. We compared each faded image, before and after normalisation, with its restained image for tissue colour, stain vectors, nucleus segmentation performance and a numerical representation from pathology foundation models. No method consistently reduced the colour difference between a faded image and its restained image, and all increased the distance between foundation models’ image representations of the two. However, most methods brought nucleus segmentation into closer agreement with that on the restained image, including methods that increased this colour difference. Colour normalisation thus does not restore faded slides, and its value for AI must be judged task by task. FadeBench lets any archive test restoration methods on its own restained sections, a step towards AI trusted across decades of pathology archives.

## 1 Introduction

Pathology archives hold decades of haematoxylin and eosin (H&E)-stained slides on which diagnoses were made [1, 2]. These slides, many linked to clinical outcomes, are becoming a major resource for artificial intelligence (AI), from survival and prognostic models [3, 4] to general-purpose pathology foundation models [5, 6]. Using this resource requires AI that works across laboratories and across the decades in which the slides were made. However, slides do not have standardised colour or maintain this: staining varies between laboratories and over time [7], and stained sections fade with age and in sunlight [8, 9]. For pathologists, fading affects diagnosis: when faded gastric and lung biopsy slides were diagnosed again, only 77.5% and 73.3% of the diagnoses matched the original ones [10]. For AI, which sees only the scanned image, colour differences are a common source of error. Models perform worse on slides from independent laboratories or with altered staining [11–14], and a lung cancer model failed even on recuts of the same tissue blocks stained in the same laboratory about eight months later [15]. Limited generalisation is probably the most important obstacle to the wide clinical use of computational pathology [16], and it remains a major challenge even for foundation models [14]. Expert recommendations call for validation on external cohorts [17] and for test data that span laboratories, staining, scanners and slide age [18]. Requirements for software that assists diagnosis from scanned slides in the USA specify training data that cover differences in slide processing and between sites [19]. For archival slides, colour is therefore not merely cosmetic: it can decide whether a model validated on today’s slides is trustworthy on those made years ago.

For computational analysis, the routine remedy is not restaining the glass but recolouring the scanned image: colour normalisation matches its colours to those of a target image (classical methods) [20–22] or learns the recolouring from example images (generative model-based methods) [23–26]. The benefit of colour normalisation for AI classification has varied with the method and appeared mainly for images from other laboratories [27], but judging whether it restores a faded slide requires a reference: the same section, its faded stain chemically removed and the section restained afresh. Studies thus far have relied on stand-ins that fall short of this, such as neighbouring sections, which do not show exactly the same cells [28, 29], or slides faded artificially rather than by age [30, 31]. For naturally faded archival slides, there is thus no way yet to tell whether colour normalisation recovers the colours a fresh stain would give or merely imposes the look of its template or example images [15, 29, 32], which could, for example, tone down a genuinely hyperchromatic tumour.

This question has grown more pressing now that pathology foundation models are a common starting point for new AI tools [33, 34]. These general-purpose models turn each image into a feature vector (a numerical representation, also known as an embedding), and because one model feeds many tools, any change in its embedding reaches all of them. In a benchmark of 20 such models, every model’s embeddings changed with the laboratory and scanner, not only with the tissue [35]; and such changes can escape the usual performance measures. When the same slides were scanned on different scanners, many tools built on these embeddings kept much the same area under the ROC curve (AUC), a standard measure of how well a tool separates cases. Yet they gave the same slide different probabilities, for example of high tumour grade, and sometimes a different predicted grade [34]. These studies concerned laboratories and scanners, not fading. It is therefore not known whether normalising a faded slide brings a foundation model’s embedding of it closer to that of the same section restained, or shifts it in ways that the usual performance measures miss.

To answer these questions, we built FadeBench, a benchmarking framework that creates the missing reference by restaining faded sections themselves. We applied it to 97 faded archival H&E sections from three cohorts, each scanned as archived, chemically destained, restained with H&E and scanned again. The restained image is thus a paired destained-restained reference that avoids the shortcomings of both stand-ins: the two images show the same cells, so they can be aligned down to single nuclei [36], and the slides faded in the archive, not in an experiment. Because restaining depends on the protocol and can itself stain unevenly [9, 10], this is an experimental reference rather than a ground truth. We tested five colour normalisation methods: three classical (Reinhard [20], Macenko [21] and Vahadane [22]) and two generative model-based (Pix2Pix [23] and StainNet [26]). We compared the images with the reference at four measures, from what the eye sees to what AI tools use: pixel colour; the estimated stain vectors, which describe the colour of each stain regardless of how much of it is present; nucleus segmentation (outlining each nucleus); and the embeddings of four pathology foundation models. For each measure, we assessed whether a method brought the faded image closer to the reference than it had been before normalisation. This design separates, on the same tissue, what time did to a slide from what an algorithm does to its image. Measured against this reference, colour normalisation rarely brought faded images closer in pixel colour or in the stain vectors, and it almost always moved the foundation models’ representation farther away. However, it often brought nucleus segmentation closer, so better agreement from an AI tool after normalisation is no proof that the image has been restored. We make the FadeBench code openly available so that any restoration method can be tested against restained sections from the archive it is meant for before being trusted on slides made years ago.

## 2 Results

### 2.1 FadeBench tests colour normalisation of faded slides against a paired destained-restained reference at four measures

To test colour normalisation of faded slides against the same tissue restained, as the FadeBench benchmarking framework does, we generated a paired reference for each archival section. Each of 97 haematoxylin and eosin (H&E)-stained sections from three cohorts was digitised as archived (the faded Original), then chemically destained, restained and digitised again. The two whole-slide images (WSIs) of each section were aligned (registered), and pairs of 3,000 *×* 3,000-pixel regions of interest (ROIs) that show the same tissue were taken (Fig. 1 **a** and **b**). The five colour normalisation methods were applied to the faded Original ROIs, and the destained-restained ROIs (without normalisation) served as the paired destained-restained reference. Pix2Pix and StainNet were trained on WSIs from cohort 1. All results come from 32 test WSIs (each section, with its two images, counts as one WSI), 7 from cohort 1 and 13 and 12 from the external cohorts 2 and 3, with 5,638 analysed ROI pairs (Supplementary Table 1).

**Fig. 1:**
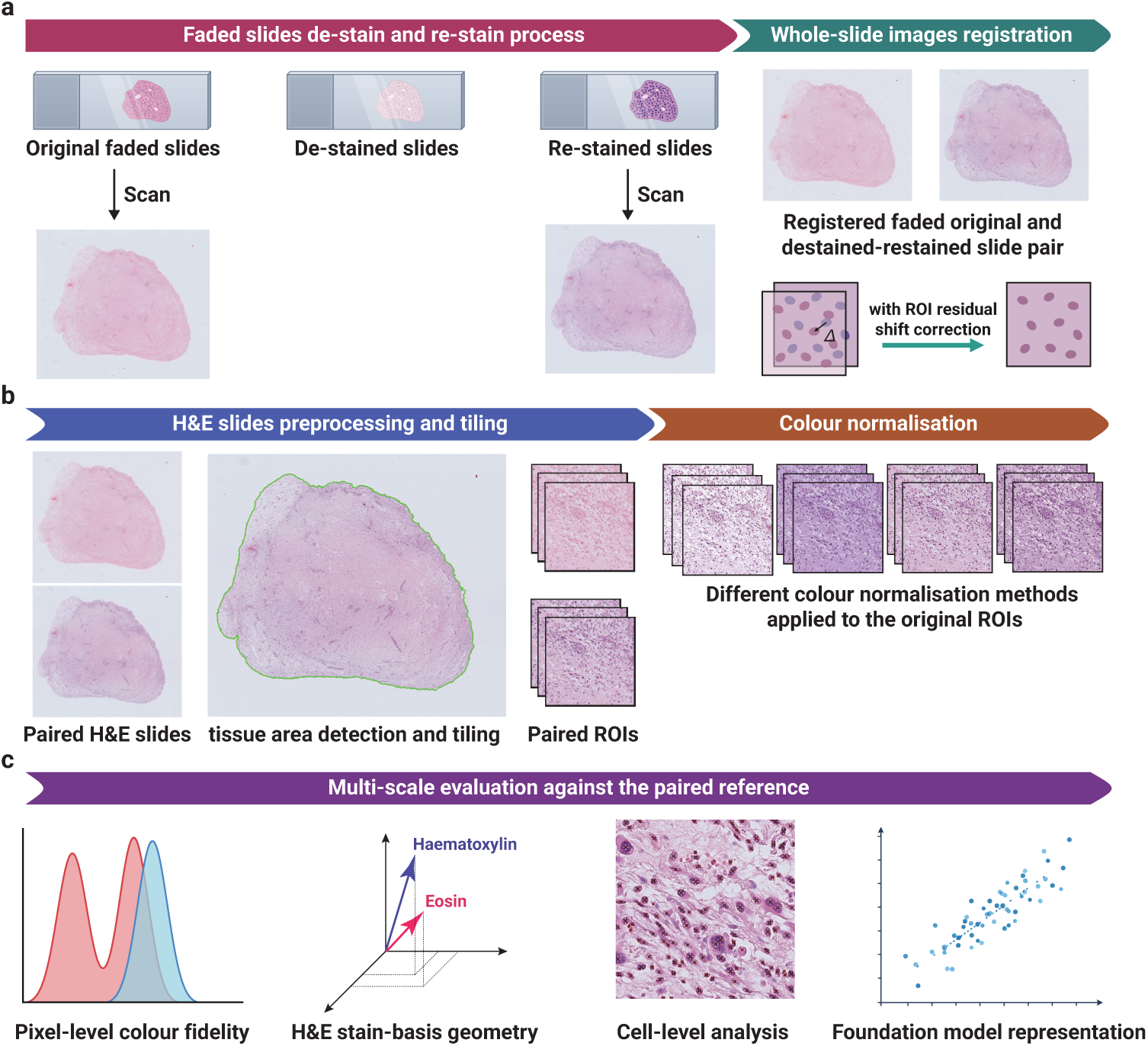
Study design for generating a paired archival H&E dataset and evaluating colour normalisation across four measures. **a**, Archival faded haematoxylin and eosin (H&E) slides were digitised, chemically destained and restained, and digitised again; the faded Original and destained-restained whole-slide images (WSIs) of each section were co-registered. The residual translation between paired regions of interest (ROIs) was estimated per ROI by phase correlation and, where it passed quality control, removed before pixel- and cell-level comparison. **b**, Tissue was detected (green outline) and tiled into spatially corresponding 3,000*×*3,000 pixel ROI pairs. Five colour-normalisation methods (Reinhard, Macenko, Vahadane, Pix2Pix and StainNet) were applied to the faded Original ROIs; their destained-restained counterparts (without normalisation) served as the paired destained-restained reference, an experimental reference rather than a ground truth. **c**, Original and normalised ROIs were compared with the reference at four measures: pixel-level colour fidelity (tissue-masked CIEDE2000 colour difference, Δ*E*_00_), H&E stain-basis geometry (estimated H-like and E-like optical-density stain vectors; Haematoxylin and Eosin arrows), cell-level analysis (CellViT nucleus-segmentation agreement) and foundation model representation (embedding distance in four pathology foundation models and an ImageNet-pretrained ResNet50). Tile stacks and bottom-row plots are illustrative.

Because a method could bring an image closer to its reference in one respect and farther in another, we compared the faded Original and each normalised image with the reference at four measures (Fig. 1 **c**). These are: (i) pixel colour (the CIEDE2000 colour difference), (ii) the geometry of two stain vectors, one haematoxylin-like (H-like) and one eosin-like (E-like), (iii) nucleus segmentation by CellViT, and (iv) the representation of the image in four pathology foundation models and an ImageNet-pretrained ResNet50. At every measure, a recovery above zero means that a method came closer to the reference than the faded Original. Each estimate has a 95% confidence interval (CI), and we call it conclusive when this interval excludes zero and inconclusive when it does not. Of the 50 overall estimates (five methods on ten measures, counting the five models separately), 42 were conclusive. Only 6 of the 42 conclusive estimates were improvements: three in CellViT agreement and three among the 45 estimates for colour, stain geometry and representation (Supplementary Tables 2, 4, 6 and 8).

### 2.2 No colour normalisation method consistently brings tissue colour closer to the destained-restained reference

We first asked whether any method brought the colour of the tissue closer to the paired reference than the faded Original. The three ROIs in Fig. 2 **a**, one from each cohort, illustrate three patterns. All five methods brought Sample A closer to its reference, all five moved Sample B farther away, and only StainNet brought Sample C closer. Across the 5,638 ROIs, the first pattern was rare (82 ROIs, 1.5%), the second was the most common (2,457 ROIs, 43.6%) and the third occurred in about a quarter (1,504 ROIs, 26.7%). Before normalisation, the colour difference between the faded Original and its reference (the baseline colour difference) varied widely between ROIs (median 5.73, range 2.18 to 46.69; Fig. 2 **b**; Supplementary Table 1). Summarised across the 32 WSIs, Reinhard, Macenko, Vahadane and Pix2Pix left tissue colour farther from the reference than the faded Original (Fig. 2 **c**; Supplementary Table 2). Their colour recovery, the amount by which a method reduces the colour difference from the reference, ranged from *−*1.55 for Pix2Pix to *−*5.55 for Reinhard, with every 95% CI below zero. StainNet’s colour recovery was inconclusive (+0.12, 95% CI *−*0.57 to +0.30).

**Fig. 2.**
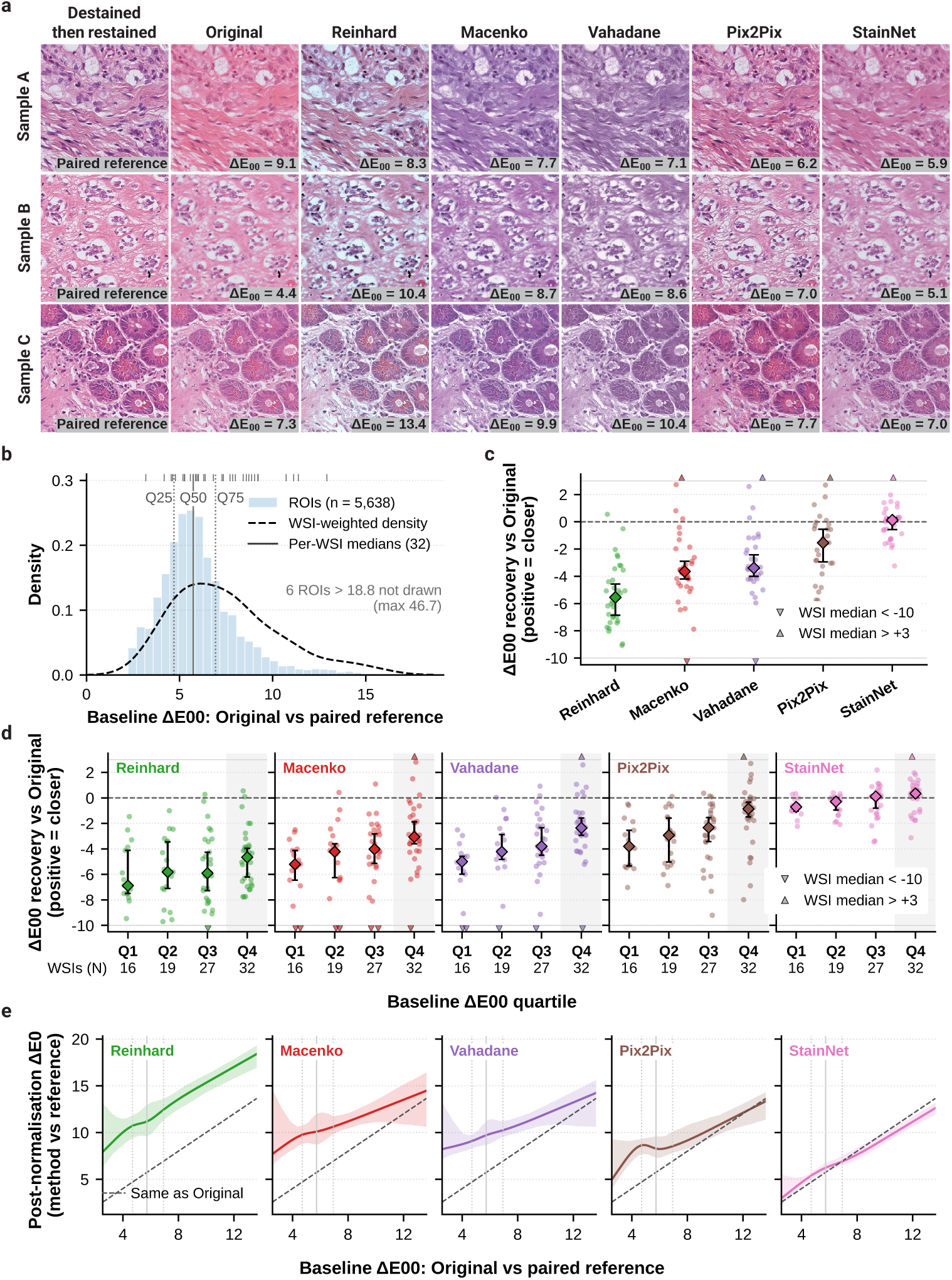
Pixel-level colour fidelity against the paired destained-restained reference. Colour difference is the CIEDE2000 difference (Δ*E*_00_) between two registered images, measured over tissue. *S* is the colour difference between the faded Original and its reference, and recovery *R* is *S* minus the colour difference between the normalised image and the reference; values above zero mean that normalisation brought the region of interest (ROI) closer to the reference. Panels b–e use 5,638 of the 5,826 candidate ROIs from 32 whole-slide images (WSIs) (Methods). **a**, One ROI from each cohort (rows), shown as the paired reference, the faded Original and each normalised image; each image except the reference is labelled with its colour difference from the reference over the whole ROI. Sample A from cohort 1, Sample B from cohort 2 and Sample C from cohort 3. **b**, Distribution of *S*: a histogram of ROIs, a density curve in which each WSI counts equally (dashed), the median of each WSI (ticks) and the quartile boundaries (vertical lines; Q25, Q50 and Q75 are the 25th, 50th and 75th percentiles). **c**, Recovery *R* for each method. **d**, Recovery *R* within the quartiles of *S* (Q1, smallest; Q4, largest, shaded), on a shared y axis; the number of WSIs in each quartile is given below its name. **e**, Colour difference after normalisation against *S*: smoothed curves in which each WSI counts equally, with pointwise 95% confidence bands from 1,000 refits to bootstrap resamples of WSIs. Vertical lines are the quartile boundaries as in b, and the dashed diagonal marks no change from the Original. In c and d, small points are the medians of individual WSIs and diamonds are the median of these WSI medians; error bars are 95% confidence intervals (CIs) from 2,000 bootstrap resamples of WSIs. Triangles mark WSI medians beyond the axis limits, and the dashed line marks zero. Each CI is read against zero; differences between methods or quartiles are descriptive (no paired or between-group test). Colours identify methods.

An overall estimate could hide a benefit confined to the ROIs that started farthest from their reference. We therefore grouped the ROIs into quartiles of the baseline colour difference, from Q1 (smallest) to Q4 (largest). Colour recovery was highest in Q4 for every method (Fig. 2 **d**; Supplementary Table 2). However, Reinhard, Macenko, Vahadane and Pix2Pix remained below zero in every quartile, with every 95% CI below zero. StainNet’s colour recovery was conclusively below zero in Q1, inconclusive in Q2 and Q3, and conclusively above zero in Q4 (+0.34, 95% CI +0.10 to +0.61; 32 WSIs). It was also conclusively above zero in the 20% and the 10% of ROIs with the largest baseline colour difference, where no other method was above zero (Supplementary Table 2).

Colour recovery is measured against the baseline colour difference, so it can rise from Q1 to Q4 even when the colour difference after normalisation does not fall. To examine the colour difference after normalisation, we modelled it as a smooth curve against the baseline colour difference (Fig. 2 **e**; Supplementary Table 3). At the median baseline colour difference (5.73), every method left a conclusively larger colour difference after normalisation. The fitted values ranged from 6.23 for StainNet to 11.18 for Reinhard, whose value was about twice the baseline colour difference. Over the range shown, Reinhard left tissue colour conclusively farther from the reference than the faded Original throughout. Macenko, Vahadane and Pix2Pix did so over most of the range, but not at the largest baseline colour differences. StainNet did so from small baseline colour differences up to just past the median. Only StainNet brought tissue colour conclusively closer to the paired reference than the faded Original, and only where the baseline colour difference was largest: in Q4 and, on the fitted curve, above 9.83, within the upper 10% of ROIs (Supplementary Tables 2 and 3).

### 2.3 Does colour normalisation bring estimated stain vectors closer to the destained-restained reference?

Pixel colour combines the two stains of an H&E image and cannot show whether each came closer to the reference. In every image, the estimated H-like and E-like stain vectors were each compared with the corresponding vector of the reference by the angle between them (Fig. 3 **a**). The recovery of a stain vector is the number of degrees by which a method reduces this angle. StainNet was the only method that brought the H-like vector conclusively closer to the reference (recovery +3.36*^◦^*, 95% CI +1.60*^◦^* to +5.81*^◦^*; Fig. 3 **b**; Supplementary Table 4). Reinhard moved this vector conclusively farther away (*−*26.42*^◦^*), and Macenko, Vahadane and Pix2Pix were inconclusive. Pix2Pix was the only method that brought the E-like vector conclusively closer (+0.63*^◦^*, 95% CI +0.21*^◦^* to +2.50*^◦^*; Fig. 3 **c**). The other four methods moved it farther away, with recovery from *−*5.67*^◦^* for StainNet to *−*8.47*^◦^* for Vahadane and every 95% CI below zero.

**Fig. 3.**
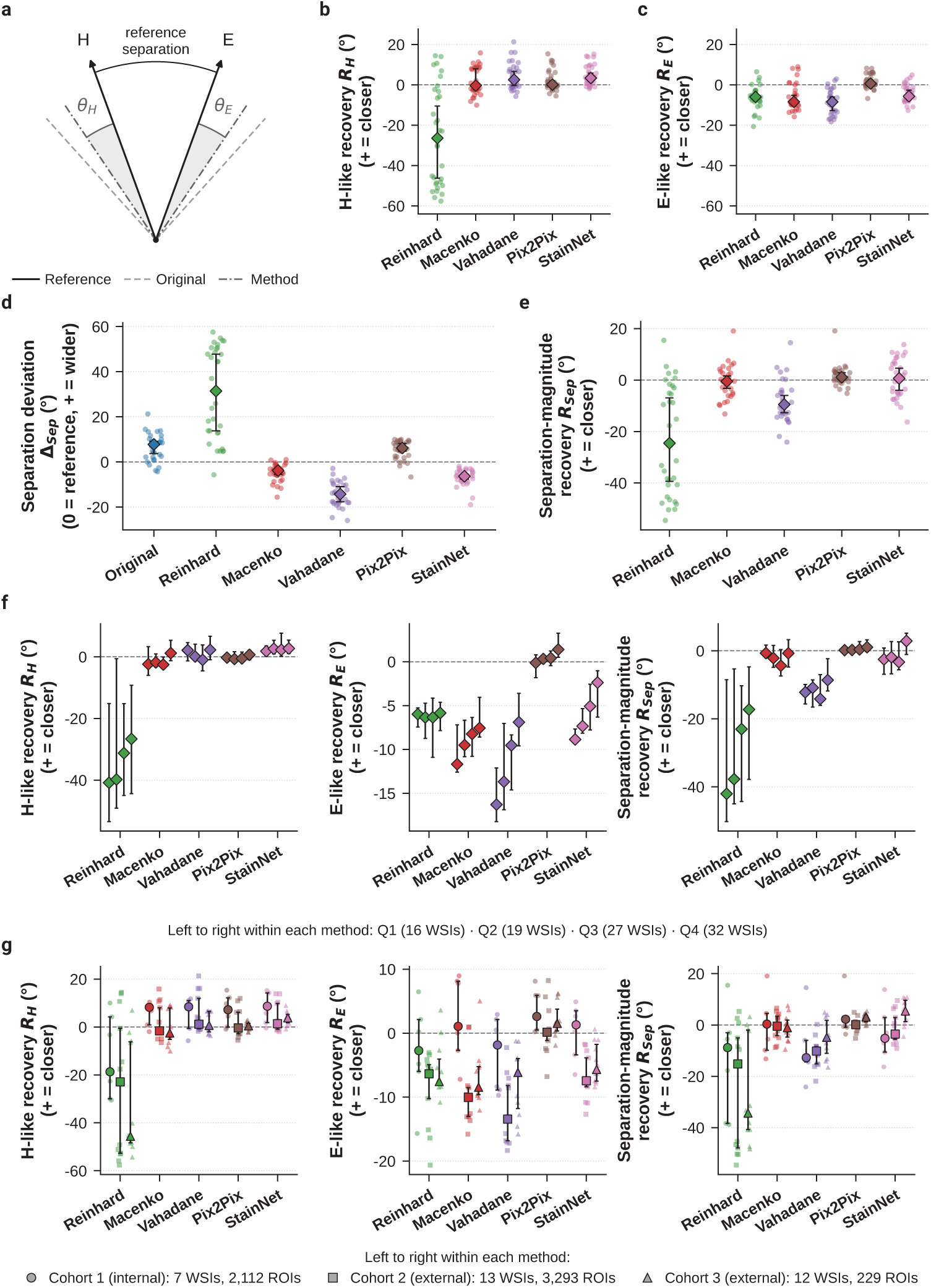
Estimated optical-density stain-vector geometry relative to the paired destained-restained reference. In each region of interest (ROI), two stain vectors were estimated in optical density (OD), one haematoxylin-like (H-like) and one eosin-like (E-like); they are estimated directions, not validated stain chemistry. All panels use 5,634 ROIs from 32 whole-slide images (WSIs), the 5,638 of Fig. 2 less 4 whose reference vectors could not be ordered (Methods). *θ*_H_ and *θ*_E_ are the angles between an image’s H-like or E-like vector and the reference’s. Recovery *R*_H_ is the Original’s *θ*_H_ minus the normalised image’s, and likewise *R*_E_. The separation deviation Δ_Sep_ is the angle between an image’s two vectors minus the reference’s (positive, wider), and recovery *R*_Sep_ is the reduction in its size. Recovery above zero means closer to the reference than the faded Original. **a**, Schematic. Black arrows are the reference vectors, grey dashed and dash-dotted lines the vectors of the Original and of a generic method, wedges *θ*_H_ and *θ*_E_, and the arc the reference separation. **b**, **c**, *R*_H_ and *R*_E_, on a shared y scale. **d**, Δ_Sep_ for the Original and each method. **e**, *R*_Sep_, computed per ROI, so not the difference between the medians in d. **f**, **g**, *R*_H_, *R*_E_ and *R*_Sep_ (left to right) within the quartiles of the Original–reference colour difference (f; Fig. 2; Q1, smallest; Q4, largest) and within cohorts (g). Strata run left to right within each method, as keyed with their WSI numbers; each facet has its own y scale. Cohort 1 is internal, the source of the slides used to train Pix2Pix and StainNet; cohorts 2 and 3 are external. Small symbols are the medians of individual WSIs (32 per condition in b–e; none in f). Diamonds (b–f) and large outlined symbols (g) are the median of WSI medians, and error bars are 95% confidence intervals from 2,000 bootstrap resamples of WSIs. Each interval is read against zero; differences between methods, quartiles or cohorts are descriptive (no paired or between-group test). Colours identify methods, and dashed lines mark zero.

Whether normalisation also brought the angle between the two stain vectors, their separation, closer to that of the reference is a separate question. The vectors of the faded Original lay wider apart than those of the reference (difference in separation +7.75*^◦^*; Fig. 3 **d**; Supplementary Table 5). Reinhard widened them further, to about four times this difference. Pix2Pix left them about as wide as in the faded Original, and Macenko, StainNet and Vahadane drew them closer together than in the reference, with every 95% CI below zero for these three methods. Separation recovery is the number of degrees by which a method reduces the size of this difference. It was conclusively above zero only for Pix2Pix (+1.10*^◦^*, 95% CI +0.04*^◦^* to +2.85*^◦^*), conclusively below zero for Reinhard and Vahadane, and inconclusive for Macenko and StainNet (Fig. 3 **e**; Supplementary Table 4). When the 4 ROIs whose reference vectors could not be ordered as H-like and E-like were included, Pix2Pix’s separation recovery became inconclusive, and no other conclusion changed (Supplementary Tables 4 and 5).

To test whether these results held across the quartiles of the baseline colour difference and across cohorts, we repeated the estimates within each (Fig. 3 **f** and **g**; Supplementary Table 4). In every quartile, StainNet brought the H-like vector conclusively closer and Reinhard moved it conclusively farther away. Reinhard, Macenko, Vahadane and StainNet moved the E-like vector conclusively farther away in every quartile. Pix2Pix brought the E-like vector conclusively closer in Q2 and Q4 and was inconclusive in Q1 and Q3. By cohort, these four E-like losses were conclusive in the external cohorts 2 and 3 but inconclusive in cohort 1 (7 WSIs), the source of the slides used to train Pix2Pix and StainNet. In cohort 1, Macenko and StainNet brought the H-like vector conclusively closer, and Pix2Pix brought the E-like vector conclusively closer. No method brought both stain vectors conclusively closer to the paired reference, whether overall, in any quartile of the baseline colour difference or in any cohort (Fig. 3 **f** and **g**; Supplementary Table 4).

### 2.4 Does colour normalisation improve nucleus segmentation compared to the destained-restained reference?

A more practical test was whether normalisation brought the output of a downstream model closer to its output on the reference. We chose nucleus segmentation by CellViT because nuclei, which haematoxylin stains, carry much of what a pathologist assesses, the task applies to every tissue in the dataset, and the same-section reference lets the nuclei in the two images be compared one by one. We compared the nuclei that CellViT segmented in the faded Original and in each normalised image with those it segmented in the paired reference. Their agreement, not accuracy against manual annotation, was summarised as panoptic quality (PQ), which is 1 when the two segmentations are identical. On the faded Original, PQ was 0.296 (Fig. 4 **a**; Supplementary Table 7). CellViT detected no nuclei in an average of 13.2% of a WSI’s faded Original ROIs, against 0.6% to 6.4% after normalisation (Fig. 4 **b**). PQ recovery is a method’s PQ minus the faded Original’s. Reinhard, Macenko and StainNet raised agreement, with PQ recovery from +0.046 for Macenko to +0.054 for StainNet and every 95% CI above zero (Fig. 4 **c**; Supplementary Table 6). Their mean PQ exceeded the faded Original’s in 28, 22 and 28 of the 32 WSIs (Supplementary Table 6). Vahadane’s PQ recovery was inconclusive. Pix2Pix lowered agreement conclusively (*−*0.073) and gave a higher mean PQ than the faded Original in only 8 WSIs (Supplementary Table 6).

**Fig. 4.**
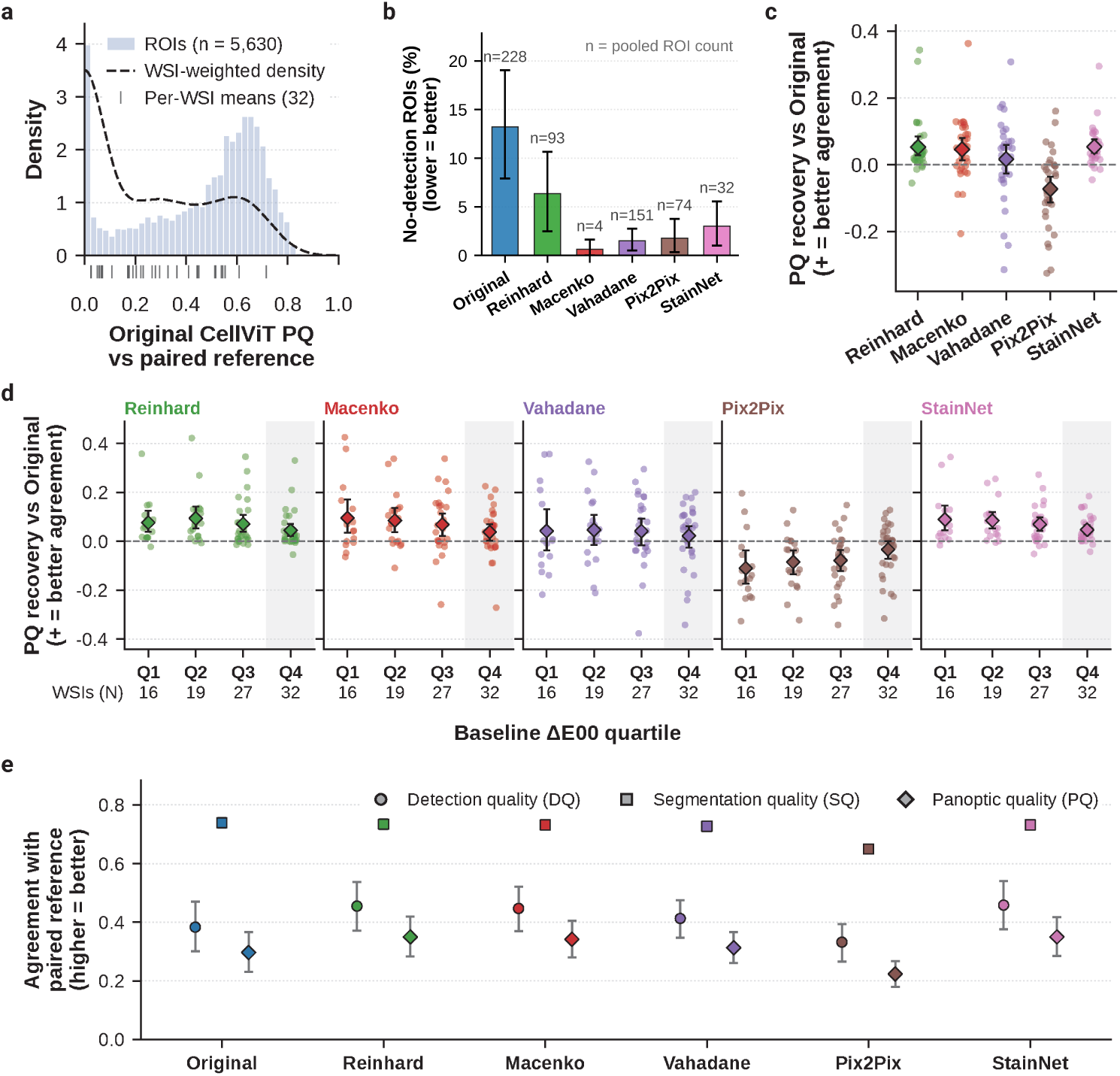
CellViT nucleus-segmentation agreement with the paired destained-restained reference. For each region of interest (ROI), the nuclei CellViT segments in the faded Original or a normalised image are compared with those it segments in the paired reference; this is agreement between two CellViT outputs, not accuracy against manual annotation. All panels use 5,630 ROIs from 32 whole-slide images (WSIs), the 5,638 of Fig. 2 less 8 without a CellViT output on the reference. Nuclei in the two segmentations are matched when their intersection over union (IoU) is at least 0.5, after removal of the residual registration shift where it passed quality control (Fig. 1; Methods). Detection quality (DQ) is the F_1_ score of this matching, segmentation quality (SQ) the mean IoU of matched nuclei, and panoptic quality (PQ) their product. PQ recovery is a method’s PQ minus the Original’s in each ROI; values above zero mean closer agreement with the reference than the faded Original. Estimates are means of per-WSI means, and error bars are 95% confidence intervals (CIs) from 2,000 bootstrap resamples of WSIs. Colours identify methods. **a**, PQ of the faded Original: a histogram of ROIs, a density curve in which each WSI counts equally (dashed) and the mean of each WSI (ticks). **b**, ROIs in which CellViT detected no nuclei (scored PQ=0): bars are the mean percentage across WSIs and numbers the pooled count of such ROIs. **c**, PQ recovery: small points are the means of individual WSIs (32 per method), diamonds are the estimates and the dashed line marks zero. **d**, PQ recovery within the quartiles of the Original–reference colour difference (Fig. 2; Q1, smallest; Q4, largest, shaded), on a shared y scale, with each quartile’s number of WSIs below its name; symbols as in c. **e**, DQ (circles), SQ (squares) and PQ (diamonds) for the Original and each method; SQ is averaged over ROIs with at least one matched nucleus, and intervals shorter than their marker are hidden. In c and d, each CI is read against zero; differences between methods or quartiles are descriptive (no paired or between-group test).

These changes could differ between the quartiles of the baseline colour difference or between cohorts. The improvements of Reinhard, Macenko and StainNet remained conclusive in both external cohorts and in every quartile of the baseline colour difference, though smaller in Q4 than in each of Q1 to Q3 (Fig. 4 **d**; Supplementary Fig. 1; Supplementary Table 6). Vahadane was inconclusive in every quartile, and Pix2Pix lowered agreement conclusively in Q1 to Q3 and was inconclusive in Q4 (Fig. 4 **d**; Supplementary Table 6). In cohort 1 (7 WSIs), however, Reinhard’s and Macenko’s PQ recoveries were inconclusive, whereas StainNet’s improvement remained conclusive (Supplementary Fig. 1; Supplementary Table 6). Vahadane lowered agreement conclusively in cohort 1 but raised it conclusively in cohort 3, and Pix2Pix lowered it conclusively in cohorts 1 and 2 (Supplementary Fig. 1; Supplementary Table 6). When every ROI rather than every WSI was weighted equally, the improvements of Reinhard and StainNet remained conclusive, but Macenko’s PQ recovery was inconclusive (Supplementary Table 6). StainNet’s improvement remained conclusive in every quartile, in every cohort and under both weightings, unlike those of Reinhard and Macenko (Supplementary Table 6).

The two factors of PQ show which part of the agreement changed (Fig. 4 **e**; Supplementary Table 7). Detection quality (DQ) is an F_1_ score of how many nuclei the two segmentations shared, and segmentation quality (SQ) measures how closely the shared nuclei overlapped. DQ rose from 0.383 on the faded Original to between 0.413 and 0.458 with Reinhard, Macenko, Vahadane and StainNet, and fell to 0.332 with Pix2Pix. SQ was between 0.727 and 0.739 for the faded Original and these four methods, and it was 0.650 for Pix2Pix. In the 5,072 ROIs in which every image shared at least one nucleus with the reference, SQ changed by no more than 0.005 with these four methods and fell by 0.087 with Pix2Pix. ROIs in which CellViT found no nuclei on the faded Original contributed less than a tenth of any conclusive improvement. CellViT agreement with the paired reference thus rose conclusively with Reinhard, Macenko and StainNet because the two segmentations shared more of their nuclei, not because the shared nuclei overlapped more closely, and fell conclusively with Pix2Pix, in both respects (Fig. 4 **c** and **e**; Supplementary Tables 6 and 7).

### 2.5 Colour normalisation moves foundation-model representations farther from the reference

Nucleus segmentation is a single task, whereas the numerical representation (embedding) that a foundation model computes from an ROI is meant to serve many. The distance between two embeddings measures how differently the model summarises two images; it does not measure how well any task is performed. For four pathology foundation models (UNI-v2, Virchow, CONCH-v1.5 and Phikon-v2) and an ImageNet-pretrained ResNet50 baseline, we measured this distance between each image and its reference. We refer to these five models as encoders. Representation recovery is above zero when normalisation shortens the distance and below zero, a loss, when it lengthens it: +1 means that the distance halved, and *−*1 that it doubled. All 25 overall estimates, for the five methods with the five encoders, were below zero, and 24 of them were conclusive; the exception was Pix2Pix with Phikon-v2 (Fig. 5 **a**; Supplementary Table 8). In these 24 combinations of method and encoder, the distance to the reference grew 1.64- to 4.40-fold. The loss was also the rule slide by slide: of the 800 estimates for single WSIs (25 combinations in each of 32 WSIs), only 49 were above zero.

**Fig. 5.**
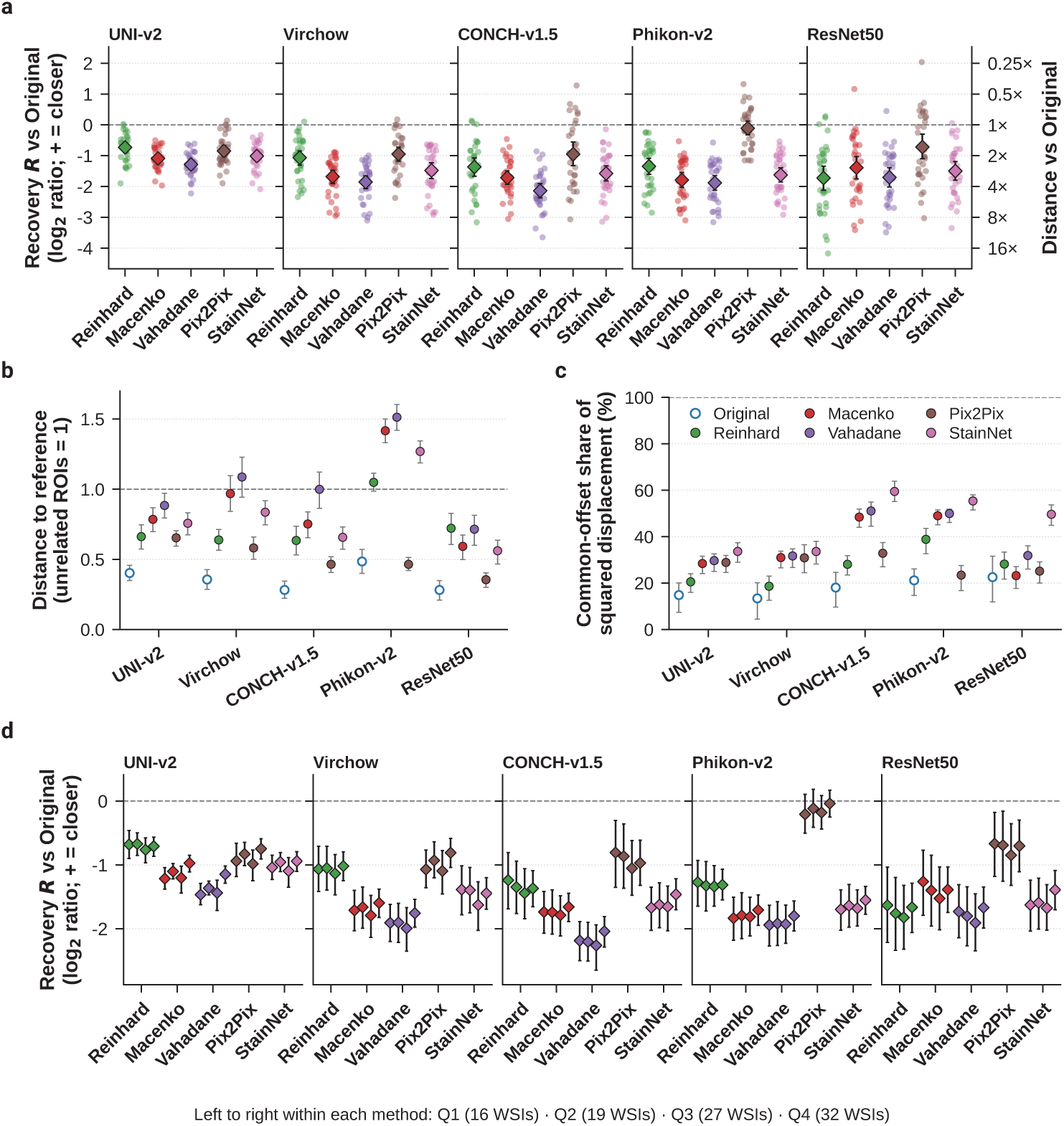
Distance of foundation-model representations from the paired destained-restained reference. Four pathology foundation models (UNI-v2, Virchow, CONCH-v1.5 and Phikon-v2) and an ImageNet-pretrained ResNet50 each convert a region of interest (ROI) into a numerical representation (an embedding). For each ROI, we measured how far the embedding of the faded Original, and of each normalised image, lies from the embedding of its paired destained-restained reference (cosine distance). **a**, Recovery *R*, the log_2_ ratio of the Original’s distance to the normalised image’s distance, for each method and encoder. Values above zero mean that normalisation brought the ROI closer to the reference; *−*1 means the distance doubled. The right-hand axis shows the same scale as a fold change in distance. Small points are individual whole-slide images (WSIs) and diamonds are means across WSIs. **b**, Distance to the reference as a multiple of the typical distance between unrelated ROIs from different WSIs (dashed line at 1), for the Original (open circles) and each method. **c**, Common-offset share: the part of each image’s squared displacement from the reference that is shared by all ROIs, which one uniform correction could undo (dashed line, 100%). The key applies to b and c. **d**, Recovery *R* as in a, within the four quartiles of the colour difference between the faded Original and its reference (Fig. 2 and Supplementary Table 1; Q1, smallest; Q4, largest), left to right within each method; the key gives the number of WSIs in each quartile. All panels use the 5,638 ROIs from 32 WSIs of Fig. 2. Estimates are means across WSIs, each WSI weighted equally (in c, computed over all ROIs; Methods), and error bars are 95% confidence intervals from 2,000 bootstrap resamples of WSIs. In a and d, each interval is read against zero; differences between methods, encoders or quartiles are descriptive (no paired or between-group test). Colours identify methods.

To judge the size of these losses, we used a yardstick: the typical distance between unrelated tissue, measured between reference ROIs from different WSIs (Fig. 5 **b**; Supplementary Tables 9 and 10). Depending on the encoder, the faded Original lay at 0.28 to 0.48 of this distance from its reference, and the normalised images lay at up to 1.51 of it. With one encoder, Phikon-v2, images normalised by Macenko, Vahadane or StainNet lay, on average, farther from their own references than unrelated pieces of tissue lie from each other (every 95% CI above 1, where 1 equals the yardstick). One uniform correction of the representation could remove only part of what still separated a normalised image from its reference: at most 59.5% of it was common to all ROIs (the common-offset share; Fig. 5 **c**; Supplementary Table 9).

A benefit might still be expected where the baseline colour difference was largest or, for Pix2Pix and StainNet, in cohort 1, from which their training slides came. In each of the four quartiles of the baseline colour difference, however, all 25 estimates were below zero, and only that of Pix2Pix with Phikon-v2 was inconclusive (Fig. 5 **d**; Supplementary Table 8). In cohort 1, where every combination had its highest recovery, Pix2Pix brought the representation conclusively closer with CONCH-v1.5, Phikon-v2 and ResNet50 (representation recovery +0.44 to +0.77, every 95% CI above zero). StainNet moved it conclusively farther away in this cohort with every encoder (Supplementary Fig. 2; Supplementary Table 8). In the external cohorts 2 and 3, all 50 estimates were below zero, 49 of them conclusively. Averaged over all 32 WSIs and over either the five encoders or the four pathology encoders alone, the loss was conclusive for every method, smallest for Pix2Pix and largest for Vahadane (Supplementary Table 11). Colour normalisation thus moved the encoders’ representation of the faded Original conclusively farther from that of the paired reference in at least 24 of the 25 combinations of method and encoder, overall, in every quartile and in both external cohorts, and brought it conclusively closer only for Pix2Pix, with three encoders, in cohort 1 (Fig. 5 **a** and **d**; Supplementary Table 8).

### 2.6 Do colour normalisation methods that bring the image closer to the reference also improve nucleus segmentation?

Each analysis so far examined one measure at a time, which left open whether the methods that came closer to the reference in the image were also those that brought better nucleus segmentation performance. Five measures describe the image rather than nucleus segmentation performance: pixel colour, the H-like and E-like stain vectors, their separation and the representation averaged over the five encoders (Fig. 6; Supplementary Table 11). Reinhard moved the image conclusively farther from the reference on all five measures, yet it was one of the three methods that improved the nucleus segmentation performance conclusively. Only Pix2Pix came conclusively closer to the reference on the E-like vector, yet only Pix2Pix lowered nucleus segmentation performance conclusively overall. When the five methods were ranked within each slide, their order on the E-like vector, on separation or on representation tended to run against their order on nucleus segmentation agreement (a negative rank correlation in at least 25 of the 32 WSIs for each of these three measures). For pixel colour and the H-like vector, the relation was inconclusive (Supplementary Table 12). This opposing order was seen only while Pix2Pix was among the methods compared: with it left out, the relation was inconclusive for all five measures (Supplementary Table 12). Anyone choosing a method from these results could simply adopt the one ranked first on a measure of the image, so we examined what nucleus segmentation agreement each such choice gave (Supplementary Table 11). On pixel colour and on the H-like stain vector, that method was StainNet (its colour recovery was inconclusive), one of the three that raised nucleus segmentation performance. On the E-like stain vector and on separation, it was Pix2Pix, the only method that lowered nucleus segmentation performance overall. Pix2Pix also ranked first on foundation model representation, where every method had a loss and Pix2Pix the smallest. Measured against the same tissue freshly stained, colour normalisation rarely brought the image of a faded slide conclusively closer (3 of the 45 overall estimates for colour, stain geometry and representation), whereas three of the five methods raised nucleus segmentation performance conclusively. For nucleus segmentation, coming conclusively closer to the reference on a measure of the image was therefore neither necessary nor sufficient for a colour normalisation method to raise agreement (Fig. 6; Supplementary Table 11).

**Fig. 6.**
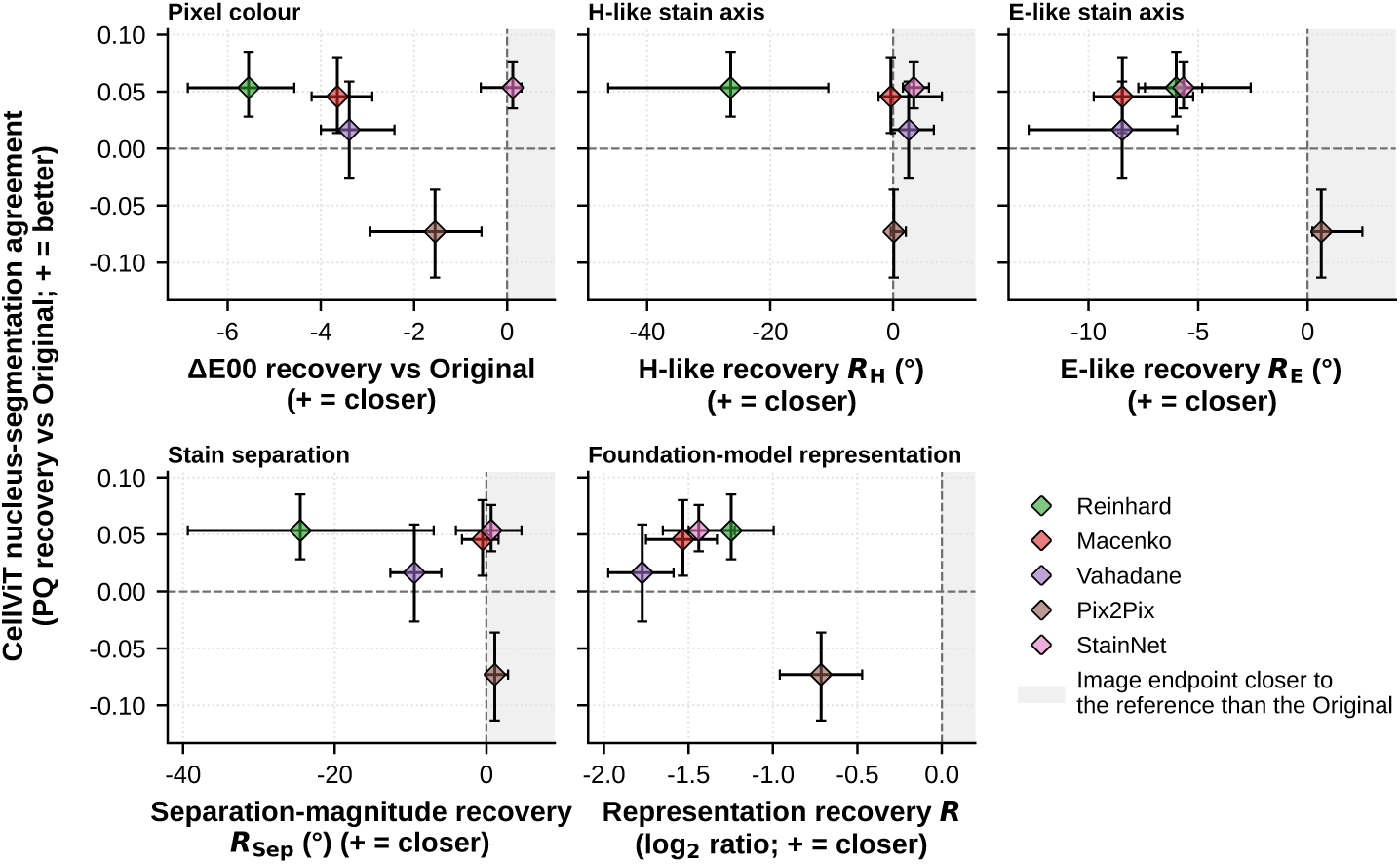
Recovery on the measures of the image and CellViT nucleus-segmentation agreement. Each scatter plot sets one measure of the image, rather than of CellViT’s output, against CellViT nucleus-segmentation agreement: pixel colour (Fig. 2 **c**), the haematoxylin-like (H-like) and eosin-like (E-like) stain vectors and stain separation (Fig. 3 **b**, **c** and **e**), and foundation-model representation (Fig. 5 **a**). The x axis is recovery on that measure in its own units: colour-difference (Δ*E*_00_) recovery *R*; the recoveries *R*_H_, *R*_E_ and *R*_Sep_ of the H-like vector angle, the E-like vector angle and the separation magnitude, in degrees; and representation recovery *R*, the log_2_ ratio of the Original’s distance to the normalised image’s distance, averaged over the five encoders of Fig. 5 (Methods). The y axis, shared by all five plots, is PQ recovery: a method’s CellViT panoptic quality (PQ) minus the Original’s (Fig. 4 **c**). On both axes, values above zero mean closer to the paired destained-restained reference than the faded Original, and dashed lines mark zero. Grey shading marks the side of each plot on which the image is closer to the reference than the Original on that measure. Each diamond is one method, placed at its two estimates across the 32 whole-slide images (WSIs), each weighted equally: the median of per-WSI medians for pixel colour and stain geometry, and the mean of per-WSI means for PQ and representation (Supplementary Table 11). Error bars are 95% confidence intervals (CIs) from 2,000 bootstrap resamples of WSIs, one for each axis, not a joint confidence region. Diamonds are translucent because markers may overlap. Populations are those of the source figures: 5,638 regions of interest (ROIs) for pixel colour and representation, 5,634 for stain geometry and 5,630 for PQ. Each CI is read against zero; differences between methods are descriptive (no paired or between-group test). Colours identify methods.

## 3 Discussion

FadeBench pairs each naturally faded archival H&E section with the same section after its faded stain is chemically removed and the section restained afresh. With this reference, we assessed to what extent five colour normalisation methods restored a faded slide, from the colour a pathologist sees to the numerical representation from a foundation model used for AI. None of the five methods restored the slides. For a typical region of a slide, every method left the colour farther from the restained section than fading had (Supplementary Table 3). No method brought the colours of both stains, haematoxylin and eosin, conclusively closer: at most, a method improved one of the two. Every method also moved the foundation models’ representation of the image farther from that of the restained section. However, three of the five methods, Reinhard, Macenko and StainNet, brought nucleus segmentation conclusively into closer agreement with that of the restained section. Colour normalisation thus changes how a faded slide appears to AI without returning it to how it would look freshly stained, and whether this change helps depends on the specific downstream task the AI performs.

Two observations help to explain this pattern. First, colour normalisation moves every image towards a standard colour appearance, rather than towards how the particular section would look freshly stained. Only in the regions whose colour had changed most did this pull bring the image closer, and only with StainNet (Supplementary Table 3). Second, an AI task does not need the colour to be correct, only the features that the task relies on. The gains in nucleus segmentation came from finding more of the nuclei that were identified on the restained section, not from outlining them more precisely (Supplementary Table 7). They also did not track how close the image came to the restained section: Reinhard moved the image farther away on every measure of the image; however, it raised nucleus segmentation agreement, and Pix2Pix, despite bringing the eosin colour closer, was the only method that lowered it conclusively overall. Colour similarity and success in a computational downstream task have parted in the same way elsewhere: among models that convert kidney images from one stain to another, the one that scored best on standard image-similarity measures did not give the best segmentation [37]; and the scores used to judge colour normalisation have not always tracked its effect on nucleus segmentation or on foundation-model representations [29, 38]. A physical reference on the same cells shows this disagreement directly for naturally faded slides, rather than inferring it from neighbouring sections or simulated fading.

For foundation models, averaged over the four pathology encoders, every method left the representation farther from that of the restained section than before (Supplementary Table 11), in agreement with studies of scanner differences, in which correcting or normalising images did not reliably make these models’ representations of the same tissue match [39–41]. This is not at odds with the finding that colour normalisation made most foundation models less sensitive to the centre an image came from [35]: making images from different laboratories look alike is a different goal from returning one slide to its own freshly stained appearance. Whether these shifts change the outcomes of tools or AI pipelines built on foundation models was not tested here. Because one foundation model feeds many tools, and a shift in its representation can change individual predictions while the AUC stays much the same [34], such shifts should be checked on each tool’s task rather than assumed harmless.

For anyone applying AI to archival slides, three practical points follow from these results. A colour-normalised image should be read as recoloured, not restored, so its colours should not be taken as those of the tissue freshly stained. Whether to normalise should be decided on the task the AI performs, in line with the call to test scanner corrections on the tasks they are meant to help [39]: the task’s results with and without normalisation should be compared, in an analysis planned in advance, against the best reference available for that task, such as expert annotation or clinical outcome. Furthermore, a claim that a method restores faded slides should be tested against a physical reference, such as the same sections destained and restained, as in FadeBench.

These conclusions have limits set by the material. The reference is a single restaining of each section: it shows the section restained now, which need not match how it looked when first stained, and it carries the variability of restaining, which depends on the protocol and can itself damage tissue [9, 10]. Detailed histopathological diagnoses and patient outcomes were not available across the three sources of slides, or were too few to analyse, so tasks that need them, such as diagnostic classification, grading or outcome prediction, were beyond this dataset. The effects on AI were instead measured where no such labels are needed, on nucleus segmentation, compared nucleus by nucleus with the segmentation of the restained section, and on the foundation models’ representation. Finally, the year each slide was stained was known only for cohorts 1 and 3. In cohort 1, slides stained longer ago differed more in colour from their reference, with tumour type taken into account, as expected if fading builds up with time and light [8, 9, 42], although changes over the years in how slides were stained and stored could contribute as well; in cohort 3, whose slides spanned fewer years, the relation was inconclusive (Supplementary Table 13). With only 7 and 12 test WSIs from these two cohorts, the effect of colour normalisation could not be related to slide age or storage.

Several next steps follow. Other tasks, such as grading or predicting outcome, and a reading study in which pathologists compare normalised and restained images would be required to show whether the changes measured here matter for diagnosis. Applied to restained sections from any archive, FadeBench can test other remedies, including image corrections designed for faded slides [31] and AI trained on destained-restained pairs to be less sensitive to fading, much as paired scans of the same slide have been used to make AI more consistent across scanners [41, 43]. It can also be used to check generative methods. Pix2Pix, like the generative AI used for virtual staining (converting a scan of unstained tissue, or of one stain, into the appearance of another stain), redraws the whole image and so can add or erase tissue structures [32, 37], changes that can escape both pathologists who have no reference image and standard image-similarity scores [44]. This study did not systematically check Pix2Pix’s images for such changes, which a same-section reference makes possible. Recording the age of each slide and how it was stored [18], and scanning slides soon after they are made [42], would let future studies separate what time and storage conditions do to a slide from how it was stained.

On this evidence, colour normalisation is not restaining, so its use has to be judged on the task it serves. By pairing faded slides with the same tissue restained, FadeBench turns the restoration of archival slides from an assumption into something that can be tested.

## 4 Methods

### Ethical approval declarations

Ethical approval for this project was provided by the UCL/UCLH Biobank for Studying Health and Disease (studies EC17.14 and EC30.22) operating under NHS HRA delegated authority (Research Ethics Committee reference: 20/YH/0088, IRAS identifier: 272816). The cohort-1 slides were held at the RNOH, a UCL satellite site licensed by the Human Tissue Authority (licence no. 12055). As all patient data were de-identified and anonymised at the point of analysis, the requirement for individual patient consent was waived.

### 4.1 Cohorts and data split

We used 97 archival haematoxylin and eosin (H&E)-stained tissue sections from three cohorts. Cohort 1 comprised 72 sections from the Royal National Orthopaedic Hospital (RNOH), mainly liposarcomas (27 pleomorphic and 1 myxoid pleomorphic) and chordomas (20), the other 24 being acral fibromyxomas, pleomorphic rhabdomyosarcomas and a few other tumours; all but two, an adenocarcinoma and a carcinoma, were bone or soft-tissue tumours. These slides originated between 1995 and 2023 (median 2009) and were digitised as archived in 2024. Cohort 2 comprised 13 sections from a histopathology teaching set of mixed tissue types and diagnoses. The age of slides in this cohort was not available. Cohort 3 comprised 12 gastrointestinal biopsies from University College London Hospitals (UCLH), stained between 2000 and 2012 (median 2002) and digitised as archived in 2021 and 2022: nine colonic, ileal or ileocolonic, seven of them with active inflammation (including ulcerative colitis and Crohn’s disease), and three duodenal or duodenal and gastric, all within normal limits. Each section was digitised as archived (the faded Original), chemically destained, restained with H&E and digitised again, giving two whole-slide images (WSIs) of the same tissue section (Fig. 1 **a**). In cohort 1, the faded Original of a slide stained longer ago differed more in colour from its restained image, with tumour type taken into account; in cohort 3, whose slides spanned fewer years, this relation was inconclusive (Supplementary Table 13).

These 97 archival slide pairs form the dataset of this study. Two of the five colour normalisation methods, Pix2Pix and StainNet (both generative model-based), are trained on example images. The dataset was therefore split by slide into a training set and a validation set, used to develop these two methods, and a test set, on which all results of colour normalisation are reported. Each slide, with its two images, counts as one WSI. All WSIs of cohorts 2 and 3 were reserved for testing by design, as cohorts external to the training slides. Each WSI was tiled into regions of interest (ROIs) of 3,000 *×* 3,000 pixels, and the slide-level split was made at random, with the number of ROIs as the target. The training, validation and test sets comprised 48, 17 and 32 WSIs, with 59.4%, 14.3% and 26.3% of the ROIs.

### 4.2 Paired destained-restained reference

The WSI scanned after restaining serves as the paired destained-restained reference for its faded Original: an experimental reference for the same tissue rather than a ground truth, because the colour of a restained section does not necessarily appear precisely as it did when first stained. The sections of cohort 1 were destained and restained following the RNOH procedure, and those of cohorts 2 and 3 following the UCLH procedure. All scans were made on one Hamamatsu NanoZoomer S360.

Previously stained slides were immersed in xylene until the coverslips could be removed without force. Slides that had been coverslipped for an extended period could require several days of immersion. After coverslip removal, the slides were transferred to fresh xylene for 5–10 min to remove residual mounting medium, followed by two or three washes in industrial denatured alcohol (IDA), depending on the procedure. Under the RNOH procedure, slides were washed twice in 99% IDA and once in 70% IDA, with gentle agitation for 2–3 min per wash, then rehydrated in running tap water for 5 min. Slides were immersed in acid alcohol for 1 min to reduce haematoxylin staining, with exposure extended to a maximum of 2 min in total if needed. They were immediately rinsed in running tap water for 5 min, then rinsed in 70% IDA for 30 s to reduce residual eosin staining. Under the UCLH procedure, slides were washed twice in 99% IDA for 10 min per wash, then gently agitated in acid alcohol and rinsed in tap water. The acid-alcohol treatment and water rinse were repeated until most of the visible staining had been removed. For H&E restaining, the slides were passed through two changes of 99% IDA for 2–3 min each and transferred to xylene for 5 min. This xylene step marked the start of each laboratory’s routine H&E staining protocol. Slides were restained by hand or on an automated stainer and coverslipped.

### 4.3 Whole-slide registration and ROI extraction

We registered each faded Original to its paired destained-restained WSI using VALIS [45] (version 1.2.0), with the destained-restained WSI as the fixed image. VALIS computed a rigid and then a non-rigid transformation on downsampled copies of the two slides, and the Original was warped onto the reference at full resolution and cropped to the extent of the reference.

ROIs were defined on the registered destained-restained WSI and read at the same coordinates from the registered Original, so that the two images of an ROI pair show the same tissue. Tissue was detected with the GrandQC tissue-detection model [46] in Trident [47, 48] (version 0.0.5, commit 475e593), the WSI was divided into non-overlapping tiles of 3,000 *×* 3,000 pixels at full resolution, and the tiles with at least 80% of their area on tissue were kept.

### 4.4 ROI eligibility

Of the 5,826 candidate ROI pairs from the 32 test WSIs, 5,638 were analysed. Each of the 188 excluded ROIs has one recorded reason, and no exclusion uses a value from any of the four measures. Seventeen ROIs reached past the scanned area of the slide: more than 1% of their pixels were pure black in the Original or the reference. A further 139 ROIs carried tissue on less than 10% of the reference image, a tissue pixel being one whose largest optical density (OD, *−* ln(*I/*255) for an 8-bit intensity *I*) over the three colour channels exceeds 0.15. Macenko and Vahadane both failed on the last 32 ROIs (from seven WSIs; 31 from cohort 3) and returned no output for them. To compare all methods on the same ROIs, we removed these ROIs from every condition. Most of these 32 carry stained tissue in the reference (tissue on a median of 23% of the reference image, against 71% in the analysed ROIs), and they lie among the candidates with the largest CIEDE2000 colour difference between the Original and the reference (median 9.8, against 5.7 in the analysed ROIs), the Original being paler in 30 of them. Their exclusion therefore records a failure of the two methods on strongly faded tissue, and it favours the two methods, whose failure is not scored.

Two of the four measures of analysis use subsets of the 5,638 ROIs. Stain-basis geometry leaves out 4 ROIs, all from one cohort-1 WSI, whose reference stain vectors could not be put in a reliable order, and is scored on 5,634 ROIs, with all 5,638 as a sensitivity population. Nucleus-segmentation agreement leaves out 8 ROIs from two cohort-2 WSIs on whose reference CellViT produced no output, and is scored on 5,630 ROIs. Pixel colour and foundation-model representation use all 5,638 ROIs: 2,116 from cohort 1, 3,293 from cohort 2 and 229 from cohort 3.

### 4.5 Residual shift correction

Whole-slide registration leaves a small residual translation between the two images of an ROI pair. For every ROI pair we therefore estimated the translation that aligns the reference with the faded Original. Both images were downsampled twofold by averaging and converted to optical density summed over the three colour channels, and the translation was found by phase correlation using scikit-image [49], refined by tenfold upsampling [50] to a precision of 0.2 pixels at full resolution. Each estimate was judged by the normalised cross-correlation (NCC) between the two optical-density images, smoothed with a Gaussian filter (standard deviation 1.5 pixels of the downsampled image), over their overlap. A shift of at most 8 pixels was accepted if the NCC did not fall, and a larger one if the NCC rose by at least 0.05 and reached at least 0.75; no shift above 500 pixels was accepted. Because whole-slide registration can leave an offset shared by the ROIs of a slide, a shift larger than 8 pixels that failed this rule was still accepted if its slide had at least three accepted shifts above 8 pixels, it lay within 10 pixels of their median and it raised the NCC by at least 0.02. An ROI whose estimate was rejected kept a zero shift. Of the 5,638 ROIs analysed, the estimate was accepted for 5,331 (94.6%) and rejected for 307. The median accepted shift was 3.2 pixels in cohort 1, 3.0 pixels in cohort 2 and 21.4 pixels in cohort 3.

Each normalised image keeps the pixel grid of its Original, so one shift per ROI pair serves every condition. The shift was applied to the reference in the two endpoints that compare the images position by position (pixel colour and nucleus-segmentation agreement). It was not applied to the stain-basis geometry, whose vectors are fitted to all tissue pixels together rather than compared pixel by pixel, or to the foundation-model embeddings, and the effect of the shift on the representation distance was not measured.

### 4.6 Colour normalisation methods

We compared five colour normalisation methods: three classical methods (Reinhard [20], Macenko [21] and Vahadane [22]) and two generative model-based methods (Pix2Pix [23] and StainNet [26]). Each was applied to the faded Original of every test ROI, and the faded Original itself (no normalisation) was kept as a sixth condition.

The classical methods were run using torch-staintools [51] (version 1.0.4). Each was fitted once, to a single target image, and then applied to every Original ROI as a whole. The target was taken from a destained-restained training WSI of cohort 1, the cohort on whose slides Pix2Pix and StainNet were trained, so that all five methods aimed at the same restained appearance. It was picked through manual examination, before any method was scored, as a tile largely filled with tissue and with crisply stained nuclei. The target’s colour and stain vectors were typical of the destained-restained ROIs of cohort 1, and it met the tissue floor and the four stain-vector criteria required of every reference ROI. One fixed target was used for every slide because this is how colour normalisation is applied to archival slides: a faded slide has no freshly stained image of its own, so it is recoloured towards a standard look taken from other slides. Only the target was fixed: each method estimated the colours or stain vectors of the Original from each ROI separately, so regions of a slide that had faded to different degrees were each normalised from their own colours. Fitting each method to the section’s own restained image would show the best that a method could do, but it needs a restained image that, outside a study like this, does not exist.

Pix2Pix and StainNet were trained on 500*×*500 pixel tiles cut from the 3,000*×*3,000 pixel ROIs of the 48 training WSIs; the tiles of the 17 validation WSIs were used to select the StainNet weights. Pix2Pix, a conditional generative adversarial network, was trained with the PyTorch implementation recommended by its authors [52] on paired Original and reference tiles, mapping the Original to the reference, for 80 epochs with a batch size of 48 and the implementation’s default architecture, losses and optimiser; the weights after the last epoch were used. StainNet was trained in the two stages its authors describe [26]: a CycleGAN [24], with the same implementation’s default architecture, losses and optimiser, was first trained on unpaired Original and reference tiles (batch size 4, 80 epochs), and a StainNet of three 1 *×* 1 convolution layers was then trained with its authors’ implementation and default settings to reproduce, pixel by pixel, the output of the CycleGAN’s Original-to-reference generator. Both were applied to tiles: each Original ROI was cut into 36 non-overlapping tiles of 500 *×* 500 pixels, each tile was normalised, and the normalised tiles were stitched back into a 3,000 *×* 3,000 pixel ROI.

### 4.7 Comparison with the paired reference at four measures

Each of the six conditions (the faded Original and its five normalised versions) was compared with the paired destained-restained reference of the same ROI at four measures: pixel colour, estimated stain-basis geometry, CellViT nucleus segmentation and foundation-model representation. The reference itself was not normalised: it is the appearance that a restoration should reach, and normalising it towards the same target would instead test whether two images of one section can be made to look alike, a different question from restoration. Each measure is an endpoint. At every measure, the recovery of a method is compared against the faded Original. A value above zero means that the normalised image, or the model output computed from it, is closer to the reference than that of the Original, zero means no change, and a value below zero means that it is farther away.

### 4.8 Pixel-level colour fidelity

Colour difference was measured as the CIEDE2000 difference (Δ*E*_00_) [53, 54], computed using scikit-image [49] after conversion from RGB to CIELAB (sRGB, D65 illuminant), over tissue only. Tissue was defined on the reference as its tissue pixels whose red value was at least their green value, a condition that removes the green-tinted scanner and stitching artefacts of a few cohort-2 WSIs. Both images were smoothed with a Gaussian filter (standard deviation 2 pixels), which reduces the effect of the sub-pixel and small non-rigid misalignment that the shift leaves. The tissue mask was then moved with the residual shift, the reference colour was sampled at the shifted position by bilinear interpolation, and only tissue inside the overlap of the two images, less a margin of 7 pixels, was scored. The colour difference of an ROI is the mean Δ*E*_00_ over a fixed random sample of up to 200,000 of its tissue pixels, the same pixels for every condition.

The colour difference between the faded Original and its reference, *S* = Δ*E*_00_(Original, reference), records how far an ROI starts from its reference and involves no normalised image. The recovery of a method is *R* = *S −* Δ*E*_00_(method, reference). The quartiles of *S* over the 5,638 analysed ROIs (cut points 4.70, 5.73 and 6.93; Supplementary Table 1) divide the ROIs into four strata, from Q1, with the smallest colour difference, to Q4, with the largest; they were computed once, and every endpoint uses the same cut points. Because *R* contains *S*, colour recovery rises from Q1 to Q4 even for a method whose colour difference after normalisation is constant. The upper 20% and 10% of *S*, nested in Q4, are tail strata for a sensitivity analysis of colour recovery (Supplementary Table 2).

To show how the colour difference after normalisation depends on *S* (Fig. 2 **e**), we modelled *R* for each method as a restricted cubic spline [55, 56] of *S* with five knots, at the 5th, 27.5th, 50th, 72.5th and 95th percentiles of *S*. The spline was fitted with a Huber loss [57], which limits the influence of the few outputs with very large colour differences, and with every WSI weighted equally. The fitted curve is drawn as *S − R*, the colour difference after normalisation, which avoids placing *S* on both axes; it is shown between the 1st and 99th percentiles of *S*, with pointwise 95% confidence bands from refits to 1,000 bootstrap resamples of WSIs.

### 4.9 Estimated stain-basis geometry

In OD, each stain contributes along one fixed direction (its stain vector), set by how it absorbs red, green and blue light. We estimated two stain vectors in OD for every image with a variant of the Macenko method [21], on the tissue pixels of the reference taken at the same positions in every image, so all six conditions of an ROI and its reference were fitted on identical pixels. The plane of the two largest principal directions of the mean-centred OD was found by singular value decomposition, the OD of each pixel, without centring, was projected onto that plane, and the 1st and 99th percentiles of the projection angles gave the two vectors. The vectors were named H-like and E-like by assigning them, at the smallest total angle, to fixed OD directions of haematoxylin and eosin [58]. These names keep the order of the vectors consistent across ROIs, but the vectors remain estimated directions, not measured stain chemistry. Before use, the estimator was tested on synthetic two-stain images with known directions, which it recovered within 5*^◦^* whenever they lay at least 10*^◦^* apart and the stain amounts differed at most fivefold.

An ROI entered this endpoint only if the vectors of its reference were identifiable, by four criteria set before any method was scored. The two vectors had to be distinct, with a second singular value at least 0.02 times the first and an angle of at least 10*^◦^* between them, and stable, moving by at most 5*^◦^* when re-estimated on each of two fixed halves of the pixels. Their order had to be unambiguous, with a difference of at least 1*^◦^* in total angle between the two ways of assigning them to haematoxylin and eosin. Four ROIs failed the last criterion.

The vectors of each condition were matched to the vectors of the reference, again at the smallest total angle. The angle between a condition’s H-like vector and that of the reference is *θ*_H_, and likewise *θ*_E_; the separation of an image is the angle between its own two vectors. Two kinds of method failure were scored by rules fixed in advance rather than excluded. When a method’s output collapsed onto a single OD direction, both of its vectors were set to the direction of its mean OD, which gives a separation of 0*^◦^*. When no direction could be estimated, both angles were set to 90*^◦^* and the separation to 0*^◦^*. The recovery of the H-like vector is *R*_H_ = *θ*_H_(Original) *− θ*_H_(method), and *R*_E_ is defined in the same way. The separation deviation Δ_Sep_ is an image’s separation minus the reference’s, positive when its vectors lie wider apart. The recovery of separation, *R*_Sep_ = *|*Δ_Sep_(Original)*| − |*Δ_Sep_(method)*|*, is formed in each ROI so that deviations of opposite sign cannot cancel. All angles are in degrees.

### 4.10 Nucleus-segmentation agreement

Nucleus segmentation was used as the downstream task for three reasons. Nuclei, which haematoxylin stains, carry much of what is assessed on H&E, and their detection and segmentation are important in their own right and underlie many applications [59]. Colour correction of sections faded by sunlight has been reported to restore the contrast between nucleus and cytoplasm and to improve the recognition of cells by AI [31]. And the task applies to every tissue in the dataset and, against a same-section reference, can be compared nucleus by nucleus without manual annotation. We segmented nuclei with CellViT++ [59, 60] (CellViT-SAM-H-x40-AMP checkpoint). It was used as released, in every ROI of the reference and of each condition, with all nuclei treated as one class, so that only the input image differed between the compared outputs.

The reference nuclei were translated by the residual shift, and nuclei of either output whose centre lay outside the overlap of the two images were dropped. A nucleus of the condition and a nucleus of the reference were then matched one to one when their intersection over union (IoU) was at least 0.5. Detection quality (DQ) is the F_1_ score of this matching, segmentation quality (SQ) the mean IoU of the matched nuclei, and panoptic quality (PQ) their product [61, 62]. An ROI in which CellViT found no nucleus in the condition, although the reference had nuclei, was scored PQ=0 and counted as a no-detection ROI; such ROIs were kept, so a failure to detect nuclei lowers a method’s score. SQ is averaged over the ROIs with at least one matched nucleus. The recovery of a method is its PQ minus the Original’s PQ in the same ROI. For each method, the WSIs whose mean recovery was above zero were also counted (Supplementary Table 6).

### 4.11 Foundation-model representation distance

We embedded every ROI of the reference and of each condition with four pathology foundation models (UNI-v2 [5], Virchow [6], CONCH-v1.5 [63, 64] and Phikon-v2 [65]) and with a ResNet50 [66] pretrained on ImageNet [67], truncated after its third residual stage (1,024 features, as implemented in Trident [47, 48]), as a baseline without pathology pretraining. The ROI was cut into 169 non-overlapping tiles of 224 *×* 224 pixels on a 13 *×* 13 grid, each tile was passed through the encoder with that encoder’s own evaluation transform, and the 169 tile embeddings were averaged into one ROI embedding. The encoders were loaded using Trident (version 0.0.5, commit 475e593) or, for UNI-v2, timm [68] (version 0.9.16).

For each encoder, the distance *d* of a condition from its reference is the cosine distance between the two ROI embeddings (one minus the cosine of the angle between them), computed in that encoder’s own feature space without centring, whitening or projection. The recovery of a method is *R* = log_2_[*d*(Original, reference)*/d*(method, reference)]; *R* = 1 means that normalisation halved the distance, and *R* = *−*1 that it doubled it. A ratio was used because the encoders’ distances lie on different scales, about tenfold apart for the Original (Supplementary Table 10); the raw difference *d*(Original, reference) *− d*(method, reference) is reported as a sensitivity analysis (Supplementary Table 8). Encoders are not statistical replicates, and each is reported separately.

Two further quantities help to read these distances. First, each distance was expressed as a multiple of the distance between unrelated tissue, the mean cosine distance over all pairs of reference ROIs from different WSIs, one value per encoder; a value of 1 means that an ROI lies as far from its own reference as unrelated tissue does. Second, the common-offset share is the part of the displacement from the reference that all ROIs have in common. With *v_i_* the difference between the condition’s and the reference’s L2-normalised embeddings of ROI *i*, it is 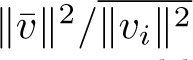 over all ROIs; a share of 100% would mean a shift that one constant correction could undo.

### 4.12 Recovery on the measures of the image and nucleus-segmentation agreement

This analysis relates the five measures of the image (pixel colour, the H-like and E-like stain vectors, stain separation and representation) to CellViT nucleus-segmentation agreement, measured as PQ recovery (Fig. 6; Supplementary Table 11). Each endpoint keeps its own units and estimator, signed so that positive means closer to the reference, and no composite score was formed. For representation, the value of a WSI is its mean *R* over the five encoders, which is possible because *R* has no units; the mean over the four pathology encoders is a sensitivity analysis.

Because the best method can differ from one slide to another, concordance was measured within each WSI: the five methods were ranked on two endpoints and the Spearman correlation between the two rankings was taken, one value per WSI. Over five methods this correlation moves in steps of 0.1, so each pair of endpoints is summarised by the numbers of WSIs with a positive and a negative correlation, with an exact two-sided sign test on the non-zero values, by the median correlation, and by the mean correlation with a bootstrap 95% confidence interval (CI). Pairs of measures of the image act as a positive control, showing that the statistic detects concordance where it exists. The analysis was repeated with each method left out in turn, with representation taken from each encoder alone or averaged over the four pathology encoders, and on the WSIs with at least 10 and at least 100 ROIs (Supplementary Table 12). To ask what choosing a normaliser by a measure of the image would give on the task, we read off the PQ recovery of the method with the highest overall recovery on each measure of the image (Supplementary Table 11); such a choice is made once and applied to every slide, so it needs no reference image for a new slide.

### 4.13 Statistics and reproducibility

Throughout, the WSI, rather than the ROI, was the unit of analysis, and the ROIs of a WSI were treated as repeated measurements of one tissue section, not as independent replicates; ROI-level distributions in the figures are descriptive. Each endpoint was summarised within each WSI and then across WSIs, each WSI was weighted equally, with an estimator chosen for the shape of the quantity. Pixel colour and stain geometry, whose ROI-level values are heavy-tailed, were summarised by the median of per-WSI medians; PQ, which is bounded and has many zeros, and representation recovery, which is close to symmetric across WSIs, by the mean of per-WSI means. For PQ, the mean over all ROIs is a sensitivity estimate (Supplementary Table 6).

The 95% CIs are percentile intervals from 2,000 bootstrap resamples of WSIs, in which WSIs are drawn with replacement and each drawn WSI brings all of its ROIs. For a quartile, a tail stratum or a cohort, the resample draws only from the WSIs that contribute ROIs to it, and the number of contributing WSIs is reported with every such estimate. The distance between unrelated tissue was re-estimated in every resample, and the common-offset share, whose direct estimate is biased upwards, is reported after bootstrap bias correction, with the basic bootstrap interval, all clipped to the range 0 to 1. Each CI is read against zero, an estimate whose CI excludes zero is called conclusive, and differences between methods, strata or cohorts are descriptive: no paired or between-group test is reported. No adjustment for multiple comparisons was made, and the sign tests of the within-slide rank correlations are reported unadjusted. All tests were two-sided, with an alpha level of 0.05.

Slide age was analysed in the two cohorts with known staining years, on all ROI pairs of the 72 cohort-1 WSIs (training, validation and test sets) and the 12 cohort-3 WSIs that met the black-pixel and tissue rules of the test set; the rule on Macenko and Vahadane does not apply, as no normalised image is involved. Each WSI was summarised by the median of *S* over its ROIs, and the staining year was related to this median by the Spearman correlation, in cohort 1 within each tumour type with at least seven WSIs and pooled within tumour types (ranks taken within each type), and in cohort 3 over its 12 WSIs, with percentile 95% CIs from 2,000 bootstrap resamples of WSIs, drawn within tumour types in cohort 1 (Supplementary Table 13). In cohort 1, tumour types were largely scanned in separate batches, so tumour type and scanning batch cannot be separated.

No sample size was calculated in advance: all ROI pairs of the 32 test WSIs (7, 13 and 12 from cohorts 1–3) that met the eligibility rules were analysed, and for slide age those of all 72 cohort-1 and 12 cohort-3 WSIs. Every random step uses a fixed seed; the seeds and the software environment are recorded with the code (Code availability).

## Data availability

The whole-slide images analysed in this study show archival patient tissue. They were used under ethical approval that covers this research project but not their public release, and the institutions that hold the slides have not authorised such release; the whole-slide images are therefore not publicly available. The results that support the findings are given in the paper and its Supplementary Information, and the source data underlying Figs 2–6 and Supplementary Figs 1 and 2 are provided in Supplementary Data 1. Twelve example regions of interest, before and after restaining and after each of the five colour normalisation methods, with CellViT nucleus outlines, and the results of this study can be explored interactively at https://cbhindex.github.io/ fadebench-explorer/

## Code availability

The code used in this study, comprising the registration of the paired whole-slide images, the extraction of the regions of interest, the classical colour normalisation methods, the application of generative-based models, the evaluation at the four measures and the scripts for the statistical analysis, is publicly available at: https://github.com/cbhindex/fadebench under the MIT licence. The repository also contains a plug-and-play Python package that runs the FadeBench evaluation at the four measures on paired faded and restained regions of interest from any archive, for any colour normalisation or restoration method (the normalised or restored images, CellViT nucleus segmentations and foundation-model embeddings are supplied by the user). Third-party software and model weights used by the code are not part of the repository and keep their own licences, some of which restrict commercial use or require registration with the provider. The code was tested under Python 3.10 with PyTorch 2.6.0 (CUDA 12); the complete tested environment is specified in environment.yml and requirements.txt in the repository, and the random seeds of the statistical analysis are fixed in the scripts.

## Author contributions

B.C.: Conceptualization, Data curation, Formal analysis, Investigation, Methodology, Software, Validation, Visualization, Writing – original draft, Writing – review & editing. T.M.: Data curation, Investigation, Writing – review & editing. D.O.: Investigation. D.B.: Investigation. F.O.: Data curation, Resources. J.C.: Resources. A.M.F.: Funding acquisition, Resources, Supervision, Writing – review & editing. M.R.-J.: Resources, Writing – review & editing. C.A.G.: Methodology, Resources, Supervision, Writing – review & editing. A.P.L.: Conceptualization, Funding acquisition, Project administration, Resources, Supervision, Writing – review & editing.

## Acknowledgements

We thank Josep Linares (HSL Advanced Diagnostics) for assistance with the destaining and restaining protocol, and the UCL/UCLH Biobank for Studying Health and Disease for providing human tissue samples and associated clinical data; the project benefited from its infrastructure, supported by core funding from the UCL Cancer Institute and the Cancer Research UK City of London Centre. The RNOH Biobank team benefits from the RNOH Research & Innovation Centre. Funding for this study was received from Bone Cancer Research Trust infrastructure grants and an RNOH NHS R&D grant, both to A.M.F. B.C. was funded by EPSRC Research Grant NR1 (EP/Y020030/1). A.M.F. was also supported by the National Institute for Health and Care Research (NIHR) UCLH Biomedical Research Centre and the UCL Experimental Cancer Medicine Centre. A.P.L. received support from an NIHR Academic Clinical Lectureship, The Jean Shanks Foundation and The Pathological Society of Great Britain & Ireland.

## Supplementary Information

### Supplementary Figures

**Supplementary Fig. 1.**
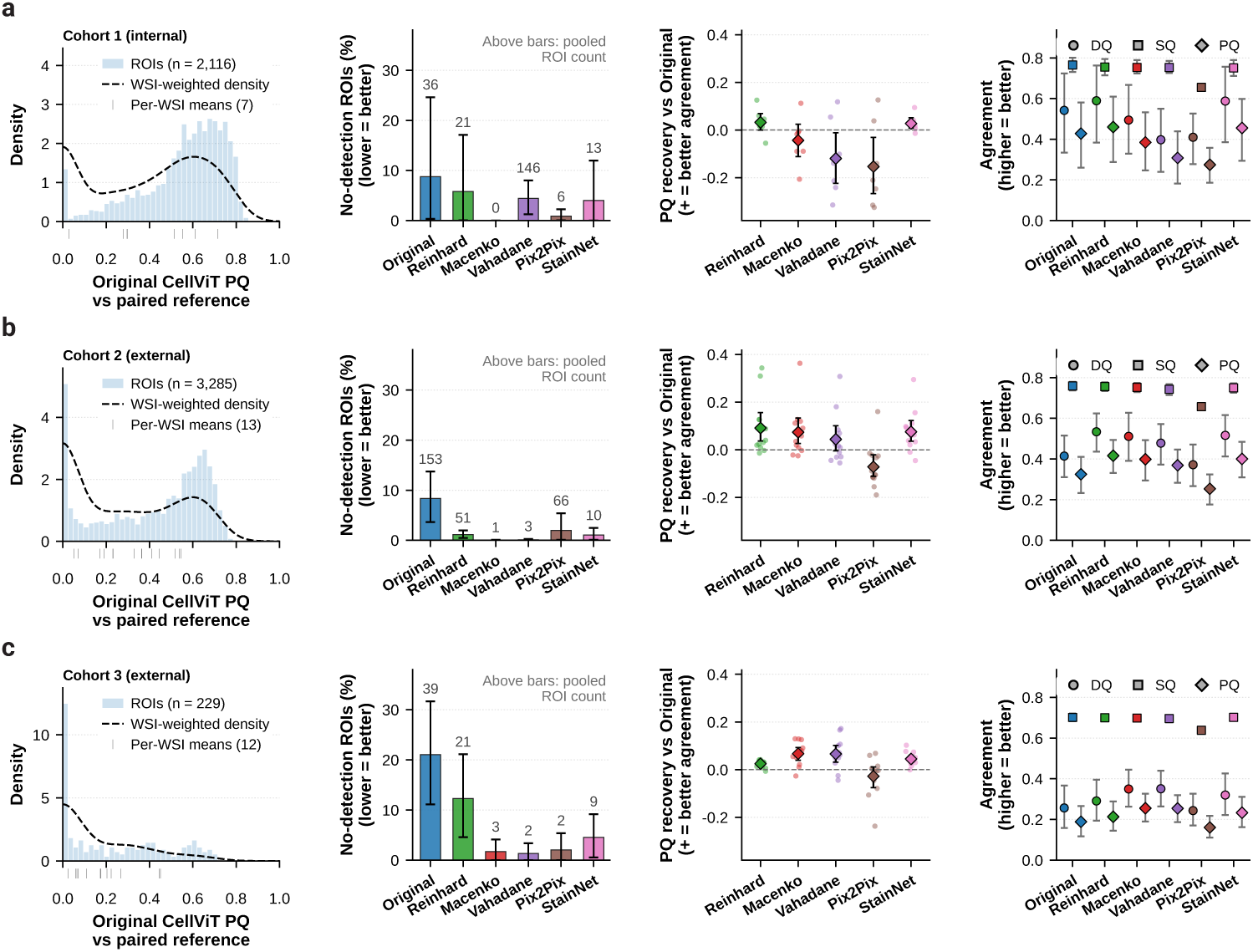
CellViT nucleus-segmentation agreement with the paired destained-restained reference, by cohort. Each row repeats Fig. 4 **a**, **b**, **c** and **e** (columns, left to right) within one cohort, with the same measures and symbols: **a**, cohort 1 (7 whole-slide images (WSIs), 2,116 regions of interest (ROIs)); **b**, cohort 2 (13 WSIs, 3,285 ROIs); **c**, cohort 3 (12 WSIs, 229 ROIs); together the 5,630 ROIs of Fig. 4. Cohort 1 is internal, the source of the slides used to train Pix2Pix and StainNet; cohorts 2 and 3 are external. The columns show the panoptic quality (PQ) of the faded Original’s agreement with the reference; the ROIs in which CellViT detected no nuclei; PQ recovery, a method’s PQ minus the Original’s; and detection quality, segmentation quality and PQ for the Original and each method. Estimates are means of per-WSI means over the cohort’s WSIs, each WSI weighted equally, and error bars are 95% confidence intervals (CIs) from 2,000 bootstrap resamples of that cohort’s WSIs. Within each column the axes are shared across cohorts, except the density axis of the first column, which is set per cohort. Fig. 4 **d** is not repeated because its quartiles are defined on the whole population. CIs of PQ recovery are read against zero; differences between methods or cohorts are descriptive (no paired or between-group test). Colours identify methods.

**Supplementary Figure 2:**
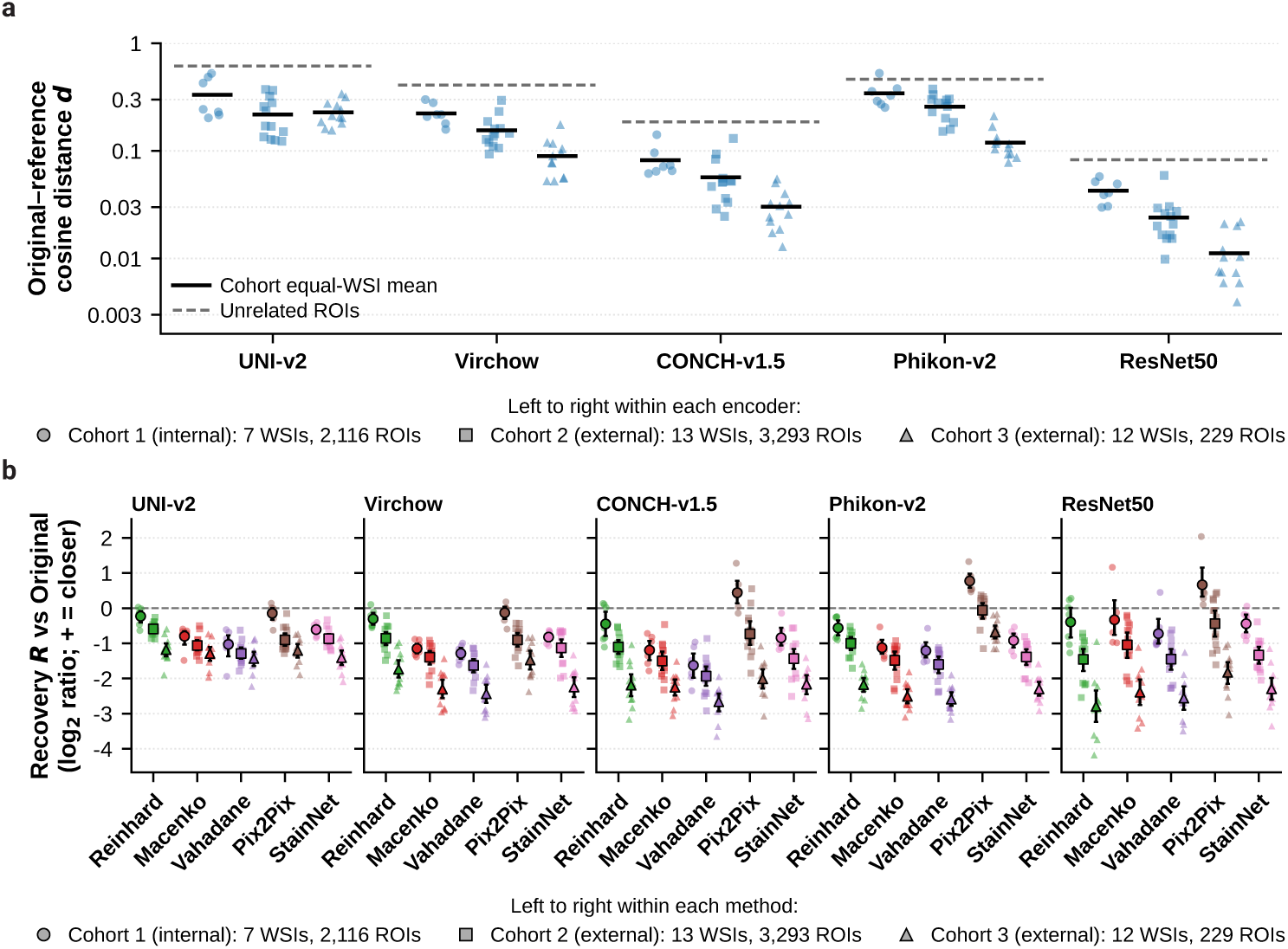
Foundation-model distance before normalisation, and recovery by cohort. Encoders, distances and recovery *R* are as in Fig. 5, for the 5,638 regions of interest (ROIs) from 32 whole-slide images (WSIs) of Fig. 5. Cohort 1 is internal, the source of the slides used to train Pix2Pix and StainNet; cohorts 2 and 3 are external. Shapes identify cohorts (circle, square, triangle), which run left to right within each group; the key gives each cohort’s numbers of WSIs and ROIs. **a**, Cosine distance *d* between the embedding of the faded Original and that of its paired destained-restained reference, for each encoder, on a log scale. Small symbols are individual WSIs, black bars are each cohort’s mean across WSIs, and dashed lines mark the typical distance between unrelated ROIs from different WSIs (Fig. 5 **b**). **b**, Recovery *R* (as in Fig. 5 **a**) within each cohort, for each method and encoder. Small symbols are individual WSIs and large outlined symbols are means across the cohort’s WSIs, each WSI weighted equally; error bars are 95% confidence intervals from 2,000 bootstrap resamples of that cohort’s WSIs. Each interval is read against zero; differences between methods or cohorts are descriptive (no paired or between-group test). Colours identify methods.

### Supplementary Tables

**Supplementary Table 1:** Baseline colour-difference strata of Fig. 2 **b** and **d** and of the tail analysis. *S* is the colour difference (Δ*E*_00_) between the faded Original and the paired destained-restained reference. The quartile bounds are the pooled 25th percentile, median and 75th percentile of *S* over the 5,638 regions of interest (ROIs) of Fig. 2; the upper 20% and 10% strata are pre-specified sensitivity subsets nested in Q4. Cohort columns give ROIs / whole-slide images (WSIs).

| Stratum | *S* range | ROIs | WSIs | Cohort 1 | Cohort 2 | Cohort 3 |
|---|---|---|---|---|---|---|
| All | 2.18–46.69 | 5,638 | 32 | 2,116 / 7 | 3,293 / 13 | 229 / 12 |
| Q1 | *S* ≤ 4.696 | 1,411 | 16 | 570 / 3 | 810 / 10 | 31 / 3 |
| Q2 | 4.696 < *S* ≤ 5.731 | 1,408 | 19 | 395 / 3 | 982 / 11 | 31 / 5 |
| Q3 | 5.731 < *S* ≤ 6.931 | 1,409 | 27 | 534 / 5 | 847 / 12 | 28 / 10 |
| Q4 | *S* > 6.931 | 1,410 | 32 | 617 / 7 | 654 / 13 | 139 / 12 |
| Upper 20% | *S* ≥ 7.345 | 1,128 | 32 | 546 / 7 | 460 / 13 | 122 / 12 |
| Upper 10% | *S* ≥ 8.676 | 564 | 29 | 353 / 6 | 143 / 12 | 68 / 11 |

**Supplementary Table 2:**
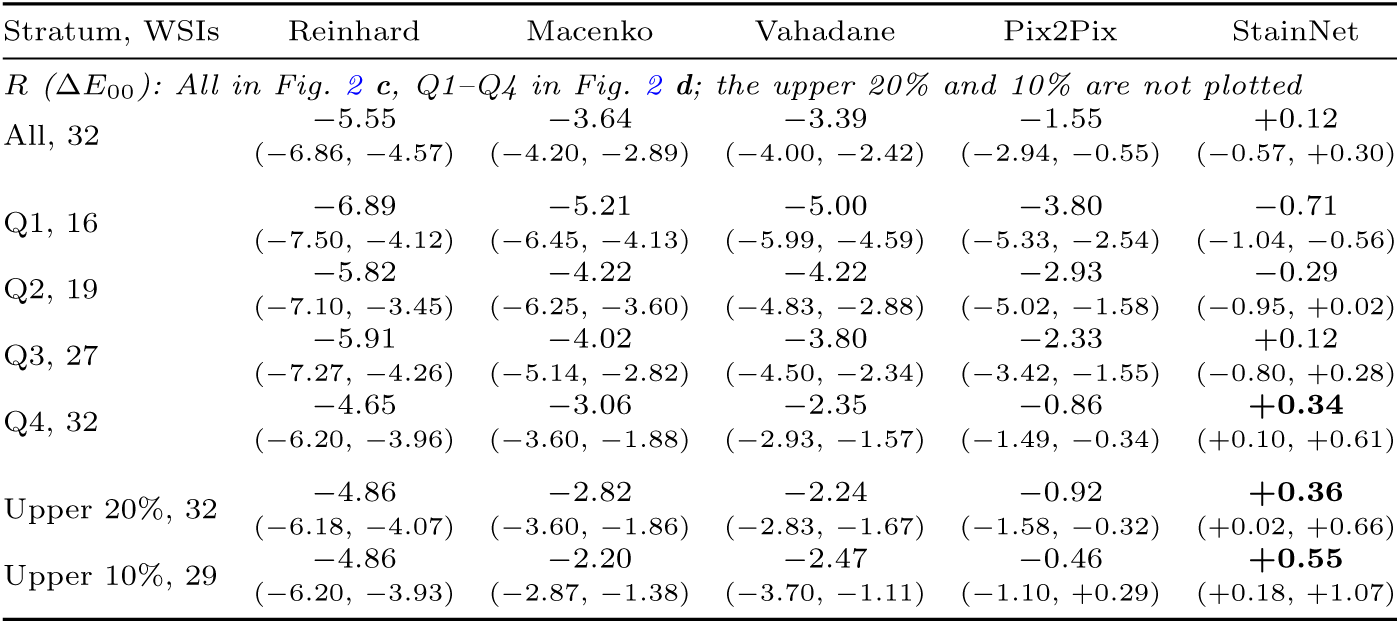
Colour recovery *R* by baseline stratum (Fig. 2 **c** and **d**, and the tail strata of Supplementary Table 1). Each cell gives the estimate and, below it, its 95% confidence interval (CI): the median of per-WSI medians over the contributing whole-slide images (WSIs; number after each stratum), each WSI weighted equally, with CIs from 2,000 bootstrap resamples of those WSIs. Population: the 5,638 regions of interest (ROIs) of Fig. 2. *S* is the colour difference (Δ*E*_00_) between the faded Original and the paired destained-restained reference. Recovery *R* is *S* minus the colour difference between the normalised image and the reference, Δ*E*_00_(method, reference); positive values are closer to the reference than the faded Original, and bold estimates have a CI entirely above zero. CIs are unadjusted; differences between strata and between methods are descriptive.

| Stratum, WSIs | Reinhard | Macenko | Vahadane | Pix2Pix | StainNet |
|---|---|---|---|---|---|
| *R (ΔE<sub>00</sub>): All in Fig. 2 **c**, Q1–Q4 in Fig. 2 **d**; the upper 20% and 10% are not plotted* |  |  |  |  |  |
| All, 32 | −5.55<br>(−6.86, −4.57) | −3.64<br>(−4.20, −2.89) | −3.39<br>(−4.00, −2.42) | −1.55<br>(−2.94, −0.55) | +0.12<br>(−0.57, +0.30) |
| Q1, 16 | −6.89<br>(−7.50, −4.12) | −5.21<br>(−6.45, −4.13) | −5.00<br>(−5.99, −4.59) | −3.80<br>(−5.33, −2.54) | −0.71<br>(−1.04, −0.56) |
| Q2, 19 | −5.82<br>(−7.10, −3.45) | −4.22<br>(−6.25, −3.60) | −4.22<br>(−4.83, −2.88) | −2.93<br>(−5.02, −1.58) | −0.29<br>(−0.95, +0.02) |
| Q3, 27 | −5.91<br>(−7.27, −4.26) | −4.02<br>(−5.14, −2.82) | −3.80<br>(−4.50, −2.34) | −2.33<br>(−3.42, −1.55) | +0.12<br>(−0.80, +0.28) |
| Q4, 32 | −4.65<br>(−6.20, −3.96) | −3.06<br>(−3.60, −1.88) | −2.35<br>(−2.93, −1.57) | −0.86<br>(−1.49, −0.34) | **+0.34**<br>(+0.10, +0.61) |
| Upper 20%, 32 | −4.86<br>(−6.18, −4.07) | −2.82<br>(−3.60, −1.86) | −2.24<br>(−2.83, −1.67) | −0.92<br>(−1.58, −0.32) | **+0.36**<br>(+0.02, +0.66) |
| Upper 10%, 29 | −4.86<br>(−6.20, −3.93) | −2.20<br>(−2.87, −1.38) | −2.47<br>(−3.70, −1.11) | −0.46<br>(−1.10, +0.29) | **+0.55**<br>(+0.18, +1.07) |

**Supplementary Table 3:**
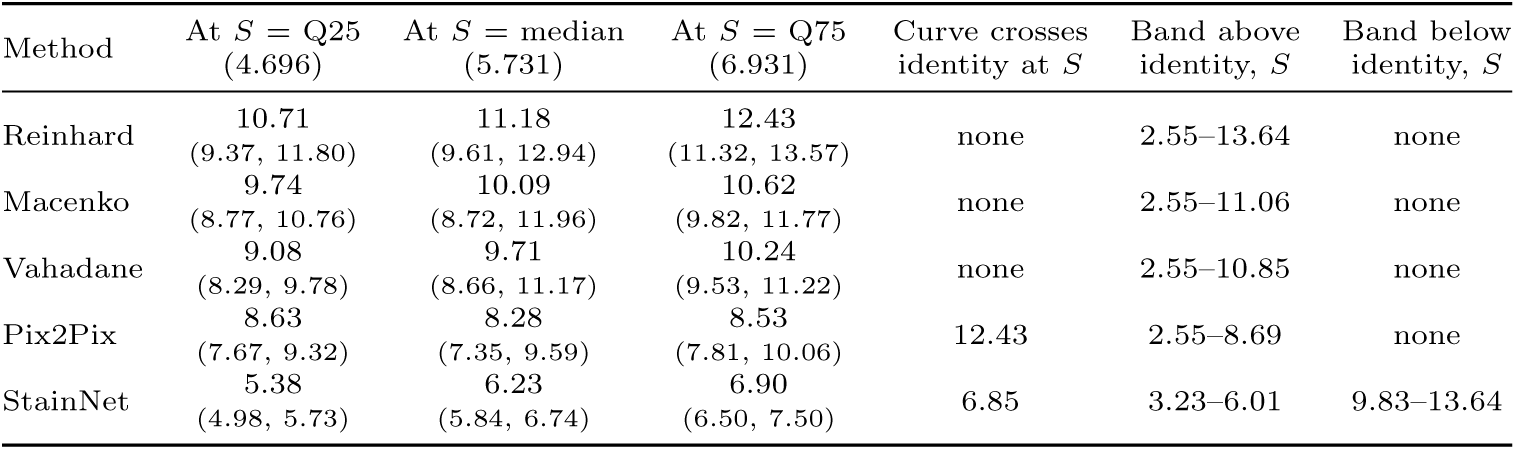
Colour difference after normalisation against the baseline colour difference (Fig. 2 **e**). *S* is the colour difference (Δ*E*_00_) between the faded Original and the paired destained-restained reference. Each cell gives the fitted colour difference after normalisation, Δ*E*_00_(method, reference), and, below it, its pointwise 95% confidence band, at the pooled 25th percentile (Q25), median and 75th percentile (Q75) of *S*; the value of *S* at which the fitted curve crosses the identity line Δ*E*_00_(method, reference) = *S*; and the ranges of *S* over which the band lies entirely above the identity (farther from the reference than the faded Original) or entirely below it (closer). The curve is a Huber-robust, five-knot restricted cubic spline fitted to all 5,638 regions of interest (ROIs) of the 32 whole-slide images (WSIs) of Fig. 2, each WSI weighted equally, and evaluated between the 1st and 99th percentiles of *S* (2.55–13.64). The bands come from 1,000 refits to bootstrap resamples of WSIs, and values between the 120 grid points are linearly interpolated. No cell is bold; the bands are unadjusted, and differences between methods are descriptive.

| Method | At *S* = Q25<br>(4.696) | At *S* = median<br>(5.731) | At *S* = Q75<br>(6.931) | Curve crosses identity at *S* | Band above identity, *S* | Band below identity, *S* |
|---|---|---|---|---|---|---|
| Reinhard | 10.71<br>(9.37, 11.80) | 11.18<br>(9.61, 12.94) | 12.43<br>(11.32, 13.57) | none | 2.55–13.64 | none |
| Macenko | 9.74<br>(8.77, 10.76) | 10.09<br>(8.72, 11.96) | 10.62<br>(9.82, 11.77) | none | 2.55–11.06 | none |
| Vahadane | 9.08<br>(8.29, 9.78) | 9.71<br>(8.66, 11.17) | 10.24<br>(9.53, 11.22) | none | 2.55–10.85 | none |
| Pix2Pix | 8.63<br>(7.67, 9.32) | 8.28<br>(7.35, 9.59) | 8.53<br>(7.81, 10.06) | 12.43 | 2.55–8.69 | none |
| StainNet | 5.38<br>(4.98, 5.73) | 6.23<br>(5.84, 6.74) | 6.90<br>(6.50, 7.50) | 6.85 | 3.23–6.01 | 9.83–13.64 |

**Supplementary Table 4:**
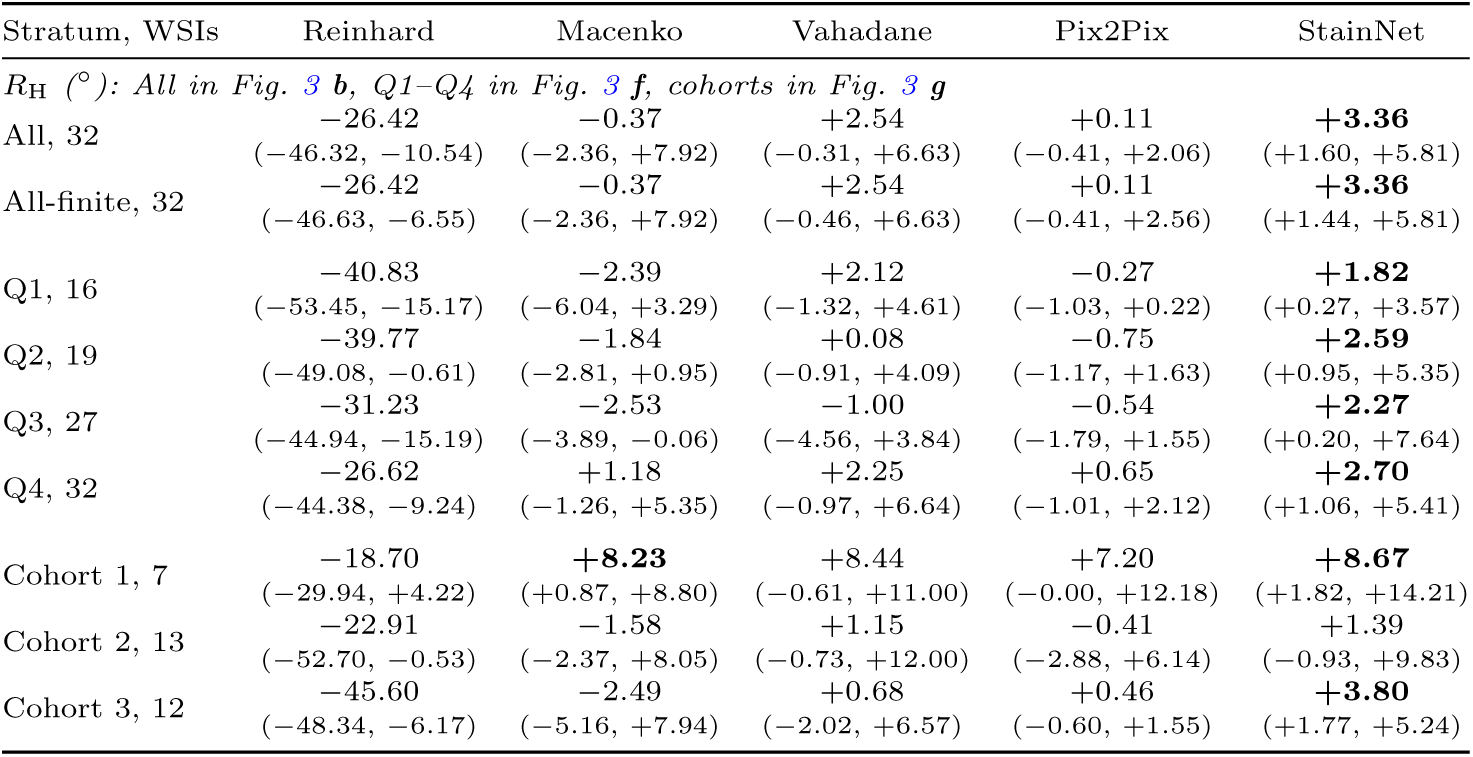
Stain-basis geometry recovery towards the paired destained-restained reference, overall, by colour-difference quartile and by cohort (Fig. 3 **b**, **c**, **e**, **f** and **g**); *R*_E_ and *R*_Sep_ continue on the next page. Each cell gives the estimate and, below it, its 95% confidence interval (CI): the median of per-WSI medians over the contributing whole-slide images (WSIs; number after each row), each WSI weighted equally, with CIs from 2,000 bootstrap resamples of those WSIs. Population: the 5,634 regions of interest (ROIs) of Fig. 3; the all-finite row is a sensitivity analysis on all 5,638 ROIs of Fig. 2, including the 4 whose reference vectors could not be ordered as H-like and E-like. The quartiles are those of Supplementary Table 1 (Q1, smallest colour difference between the faded Original and its reference; Q4, largest) without those 4 ROIs (one cohort-1 WSI), so Q1–Q4 hold 1,411, 1,407, 1,406 and 1,410 ROIs. Cohort 1 (2,112 ROIs) is internal, the source of the slides used to train Pix2Pix and StainNet; cohorts 2 (3,293 ROIs) and 3 (229 ROIs) are external. *R*_H_ and *R*_E_ are the recovery of the angle between a condition’s H-like or E-like vector and the reference’s, and *R*_Sep_ the recovery of the separation magnitude, all in degrees. Positive values are closer to the reference than the faded Original, and bold estimates have a CI entirely above zero; the bound printed as *−*0.00 lies just below zero. CIs are unadjusted; differences between rows and between methods are descriptive.

| Stratum, WSIs | Reinhard | Macenko | Vahadane | Pix2Pix | StainNet |
|---|---|---|---|---|---|
| *R*<sub>H</sub> *(°): All in Fig. 3 **b**, Q1–Q4 in Fig. 3 **f**, cohorts in Fig. 3 **g*** |  |  |  |  |  |
| All, 32 | −26.42<br>(−46.32, −10.54) | −0.37<br>(−2.36, +7.92) | +2.54<br>(−0.31, +6.63) | +0.11<br>(−0.41, +2.06) | **+3.36**<br>(+1.60, +5.81) |
| All-finite, 32 | −26.42<br>(−46.63, −6.55) | −0.37<br>(−2.36, +7.92) | +2.54<br>(−0.46, +6.63) | +0.11<br>(−0.41, +2.56) | **+3.36**<br>(+1.44, +5.81) |
| Q1, 16 | −40.83<br>(−53.45, −15.17) | −2.39<br>(−6.04, +3.29) | +2.12<br>(−1.32, +4.61) | −0.27<br>(−1.03, +0.22) | **+1.82**<br>(+0.27, +3.57) |
| Q2, 19 | −39.77<br>(−49.08, −0.61) | −1.84<br>(−2.81, +0.95) | +0.08<br>(−0.91, +4.09) | −0.75<br>(−1.17, +1.63) | **+2.59**<br>(+0.95, +5.35) |
| Q3, 27 | −31.23<br>(−44.94, −15.19) | −2.53<br>(−3.89, −0.06) | −1.00<br>(−4.56, +3.84) | −0.54<br>(−1.79, +1.55) | **+2.27**<br>(+0.20, +7.64) |
| Q4, 32 | −26.62<br>(−44.38, −9.24) | +1.18<br>(−1.26, +5.35) | +2.25<br>(−0.97, +6.64) | +0.65<br>(−1.01, +2.12) | **+2.70**<br>(+1.06, +5.41) |
| Cohort 1, 7 | −18.70<br>(−29.94, +4.22) | **+8.23**<br>(+0.87, +8.80) | +8.44<br>(−0.61, +11.00) | +7.20<br>(−0.00, +12.18) | **+8.67**<br>(+1.82, +14.21) |
| Cohort 2, 13 | −22.91<br>(−52.70, −0.53) | −1.58<br>(−2.37, +8.05) | +1.15<br>(−0.73, +12.00) | −0.41<br>(−2.88, +6.14) | +1.39<br>(−0.93, +9.83) |
| Cohort 3, 12 | −45.60<br>(−48.34, −6.17) | −2.49<br>(−5.16, +7.94) | +0.68<br>(−2.02, +6.57) | +0.46<br>(−0.60, +1.55) | **+3.80**<br>(+1.77, +5.24) |

**Supplementary Table 4:**
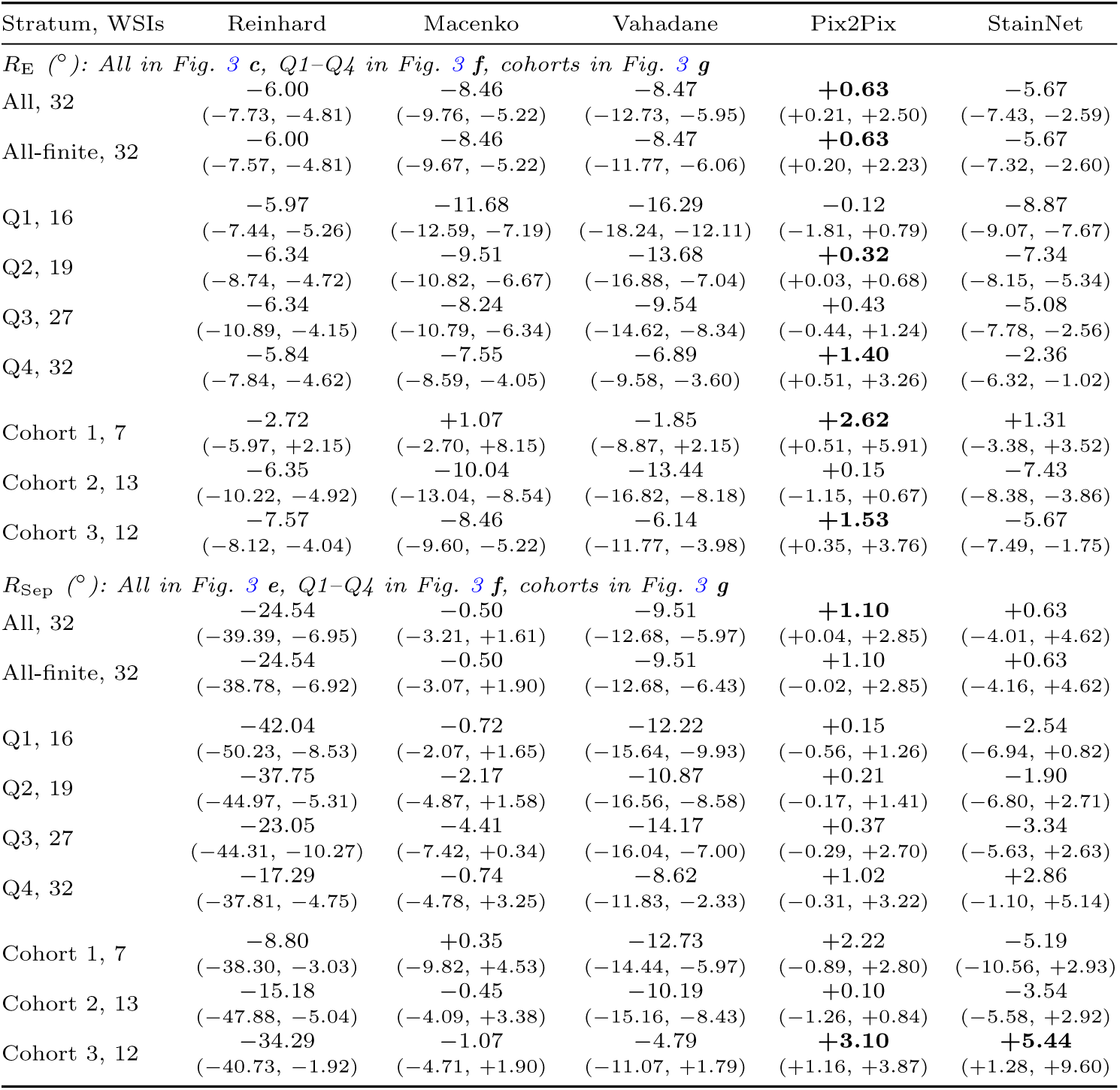
Stain-basis geometry recovery towards the paired destained-restained reference, overall, by colour-difference quartile and by cohort (continued): *R*_E_ and *R*_Sep_. Rows, estimates and notes as in the first part.

| Stratum, WSIs | Reinhard | Macenko | Vahadane | Pix2Pix | StainNet |
|---|---|---|---|---|---|
| *R<sub>E</sub> (°): All in Fig. 3 **c**, Q1–Q4 in Fig. 3 **f**, cohorts in Fig. 3 **g*** |  |  |  |  |  |
| All, 32 | −6.00<br>(−7.73, −4.81) | −8.46<br>(−9.76, −5.22) | −8.47<br>(−12.73, −5.95) | **+0.63**<br>(+0.21, +2.50) | −5.67<br>(−7.43, −2.59) |
| All-finite, 32 | −6.00<br>(−7.57, −4.81) | −8.46<br>(−9.67, −5.22) | −8.47<br>(−11.77, −6.06) | **+0.63**<br>(+0.20, +2.23) | −5.67<br>(−7.32, −2.60) |
| Q1, 16 | −5.97<br>(−7.44, −5.26) | −11.68<br>(−12.59, −7.19) | −16.29<br>(−18.24, −12.11) | −0.12<br>(−1.81, +0.79) | −8.87<br>(−9.07, −7.67) |
| Q2, 19 | −6.34<br>(−8.74, −4.72) | −9.51<br>(−10.82, −6.67) | −13.68<br>(−16.88, −7.04) | **+0.32**<br>(+0.03, +0.68) | −7.34<br>(−8.15, −5.34) |
| Q3, 27 | −6.34<br>(−10.89, −4.15) | −8.24<br>(−10.79, −6.34) | −9.54<br>(−14.62, −8.34) | +0.43<br>(−0.44, +1.24) | −5.08<br>(−7.78, −2.56) |
| Q4, 32 | −5.84<br>(−7.84, −4.62) | −7.55<br>(−8.59, −4.05) | −6.89<br>(−9.58, −3.60) | **+1.40**<br>(+0.51, +3.26) | −2.36<br>(−6.32, −1.02) |
| Cohort 1, 7 | −2.72<br>(−5.97, +2.15) | +1.07<br>(−2.70, +8.15) | −1.85<br>(−8.87, +2.15) | **+2.62**<br>(+0.51, +5.91) | +1.31<br>(−3.38, +3.52) |
| Cohort 2, 13 | −6.35<br>(−10.22, −4.92) | −10.04<br>(−13.04, −8.54) | −13.44<br>(−16.82, −8.18) | +0.15<br>(−1.15, +0.67) | −7.43<br>(−8.38, −3.86) |
| Cohort 3, 12 | −7.57<br>(−8.12, −4.04) | −8.46<br>(−9.60, −5.22) | −6.14<br>(−11.77, −3.98) | **+1.53**<br>(+0.35, +3.76) | −5.67<br>(−7.49, −1.75) |
| *R<sub>Sep</sub> (°): All in Fig. 3 **e**, Q1–Q4 in Fig. 3 **f**, cohorts in Fig. 3 **g*** |  |  |  |  |  |
| All, 32 | −24.54<br>(−39.39, −6.95) | −0.50<br>(−3.21, +1.61) | −9.51<br>(−12.68, −5.97) | **+1.10**<br>(+0.04, +2.85) | +0.63<br>(−4.01, +4.62) |
| All-finite, 32 | −24.54<br>(−38.78, −6.92) | −0.50<br>(−3.07, +1.90) | −9.51<br>(−12.68, −6.43) | +1.10<br>(−0.02, +2.85) | +0.63<br>(−4.16, +4.62) |
| Q1, 16 | −42.04<br>(−50.23, −8.53) | −0.72<br>(−2.07, +1.65) | −12.22<br>(−15.64, −9.93) | +0.15<br>(−0.56, +1.26) | −2.54<br>(−6.94, +0.82) |
| Q2, 19 | −37.75<br>(−44.97, −5.31) | −2.17<br>(−4.87, +1.58) | −10.87<br>(−16.56, −8.58) | +0.21<br>(−0.17, +1.41) | −1.90<br>(−6.80, +2.71) |
| Q3, 27 | −23.05<br>(−44.31, −10.27) | −4.41<br>(−7.42, +0.34) | −14.17<br>(−16.04, −7.00) | +0.37<br>(−0.29, +2.70) | −3.34<br>(−5.63, +2.63) |
| Q4, 32 | −17.29<br>(−37.81, −4.75) | −0.74<br>(−4.78, +3.25) | −8.62<br>(−11.83, −2.33) | +1.02<br>(−0.31, +3.22) | +2.86<br>(−1.10, +5.14) |
| Cohort 1, 7 | −8.80<br>(−38.30, −3.03) | +0.35<br>(−9.82, +4.53) | −12.73<br>(−14.44, −5.97) | +2.22<br>(−0.89, +2.80) | −5.19<br>(−10.56, +2.93) |
| Cohort 2, 13 | −15.18<br>(−47.88, −5.04) | −0.45<br>(−4.09, +3.38) | −10.19<br>(−15.16, −8.43) | +0.10<br>(−1.26, +0.84) | −3.54<br>(−5.58, +2.92) |
| Cohort 3, 12 | −34.29<br>(−40.73, −1.92) | −1.07<br>(−4.71, +1.90) | −4.79<br>(−11.07, +1.79) | **+3.10**<br>(+1.16, +3.87) | **+5.44**<br>(+1.28, +9.60) |

**Supplementary Table 5:** Signed separation deviation Δ_Sep_ (Fig. 3 **d**). Each cell gives the estimate and, below it, its 95% confidence interval (CI): the median of per-WSI medians over the 32 whole-slide images (WSIs), each WSI weighted equally, with CIs from 2,000 bootstrap resamples of WSIs. Δ_Sep_ is the angle between a condition’s H-like and E-like vectors minus that of the paired destained-restained reference, in degrees: 0 is the reference separation, and positive values are wider. It is not a recovery measure, so no cell is bold. Populations: the primary population, the 5,634 regions of interest (ROIs) of Fig. 3; and the all-finite sensitivity population, all 5,638 ROIs of Fig. 2, including the 4 whose reference vectors could not be ordered as H-like and E-like. CIs are unadjusted; differences between conditions are descriptive.

| Original | Reinhard | Macenko | Vahadane | Pix2Pix | StainNet |
|---|---|---|---|---|---|
| Δ<sub>Sep</sub> *(°), primary population of 5,634 ROIs (Fig. 3 **d**)* |  |  |  |  |  |
| +7.75 | +31.41 | −3.82 | −14.29 | +6.15 | −6.37 |
| (+3.70, +9.10) | (+13.79, +47.75) | (−5.53, −3.05) | (−17.70, −10.98) | (+4.70, +8.17) | (−7.63, −5.46) |
| Δ<sub>Sep</sub> *(°), all-finite population of 5,638 ROIs* |  |  |  |  |  |
| +7.75 | +31.41 | −3.82 | −14.29 | +6.15 | −6.37 |
| (+3.30, +9.07) | (+14.87, +47.69) | (−5.53, −2.97) | (−17.70, −11.69) | (+4.70, +8.23) | (−7.63, −5.06) |

**Supplementary Table 6:** CellViT panoptic quality (PQ) recovery towards the paired destained-restained reference, overall, by colour-difference quartile and by cohort (Fig. 4 **c** and **d**; Supplementary Fig. 1), with the number of whole-slide images (WSIs) in which each method raised mean PQ. Each cell above the last row gives the estimate and, below it, its 95% confidence interval (CI): the mean of per-WSI means over the contributing WSIs (number after each row label), each WSI weighted equally, with CIs from 2,000 bootstrap resamples of those WSIs. Population: the 5,630 regions of interest (ROIs) of Fig. 4. The ROI-weighted row (not plotted) is a sensitivity estimate: the mean over all ROIs, with the same bootstrap. The quartiles are those of Supplementary Table 1 (Q1, smallest colour difference between the faded Original and its reference; Q4, largest) without the 8 ROIs whose reference has no CellViT output (two cohort-2 WSIs), so Q1–Q4 hold 1,410, 1,408, 1,408 and 1,404 ROIs. Cohort 1 (2,116 ROIs) is internal, the source of the slides used to train Pix2Pix and StainNet; cohorts 2 (3,285 ROIs) and 3 (229 ROIs) are external. ΔPQ is a method’s PQ of CellViT agreement with the reference minus the faded Original’s, per ROI; positive values are closer agreement than the Original, and bold estimates have a CI entirely above zero. The bound printed as *−*0.000 lies just below zero and the one printed as +0.000 just above it. CIs are unadjusted; differences between rows and between methods are descriptive. The last row (not plotted) gives the number of WSIs, of 32, whose mean ΔPQ was above zero, that is, in which the method’s mean PQ was higher than the faded Original’s; these counts have no CI.

| Stratum, WSIs | Reinhard | Macenko | Vahadane | Pix2Pix | StainNet |
|---|---|---|---|---|---|
| *ΔPQ: All in Fig. 4 **c**, Q1–Q4 in Fig. 4 **d**, cohorts in Supplementary Fig. 1* |  |  |  |  |  |
| All, 32 | **+0.053**<br>(+0.028, +0.085) | **+0.046**<br>(+0.014, +0.080) | +0.016<br>(−0.026, +0.059) | −0.073<br>(−0.113, −0.036) | **+0.054**<br>(+0.035, +0.076) |
| ROI-weighted, 32 | **+0.074**<br>(+0.039, +0.119) | +0.033<br>(−0.026, +0.090) | −0.031<br>(−0.102, +0.041) | −0.130<br>(−0.190, −0.062) | **+0.062**<br>(+0.036, +0.093) |
| Q1, 16 | **+0.076**<br>(+0.039, +0.124) | **+0.095**<br>(+0.034, +0.170) | +0.042<br>(−0.039, +0.130) | −0.110<br>(−0.174, −0.037) | **+0.089**<br>(+0.044, +0.145) |
| Q2, 19 | **+0.093**<br>(+0.052, +0.142) | **+0.085**<br>(+0.037, +0.135) | +0.046<br>(−0.015, +0.107) | −0.085<br>(−0.135, −0.038) | **+0.084**<br>(+0.052, +0.119) |
| Q3, 27 | **+0.071**<br>(+0.038, +0.107) | **+0.068**<br>(+0.021, +0.113) | +0.041<br>(−0.016, +0.091) | −0.079<br>(−0.122, −0.036) | **+0.069**<br>(+0.043, +0.099) |
| Q4, 32 | **+0.044**<br>(+0.022, +0.072) | **+0.038**<br>(+0.003, +0.068) | +0.022<br>(−0.026, +0.062) | −0.034<br>(−0.073, +0.000) | **+0.047**<br>(+0.030, +0.065) |
| Cohort 1, 7 | +0.032<br>(−0.000, +0.069) | −0.043<br>(−0.111, +0.025) | −0.119<br>(−0.224, −0.012) | −0.153<br>(−0.267, −0.030) | **+0.027**<br>(+0.008, +0.052) |
| Cohort 2, 13 | **+0.091**<br>(+0.037, +0.157) | **+0.074**<br>(+0.027, +0.133) | +0.044<br>(−0.004, +0.101) | −0.071<br>(−0.111, −0.021) | **+0.076**<br>(+0.036, +0.123) |
| Cohort 3, 12 | **+0.025**<br>(+0.016, +0.033) | **+0.067**<br>(+0.039, +0.093) | **+0.066**<br>(+0.031, +0.101) | −0.028<br>(−0.075, +0.011) | **+0.045**<br>(+0.030, +0.060) |
| *WSIs with mean ΔPQ above zero, of 32 (not plotted)* |  |  |  |  |  |
| All, 32 | 28 | 22 | 20 | 8 | 28 |

**Supplementary Table 7:** CellViT agreement with the paired destained-restained reference by condition, overall and by cohort: detection, segmentation and panoptic quality, and the regions of interest (ROIs) in which CellViT detected no nuclei (Fig. 4 **b** and **e**; Supplementary Fig. 1); the no-detection blocks continue on the next page. Each cell gives the estimate and, below it, its 95% confidence interval (CI): the mean of per-WSI means over the contributing whole-slide images (WSIs; number after each row), each WSI weighted equally, with CIs from 2,000 bootstrap resamples of those WSIs. Nuclei are matched when their intersection over union (IoU) is at least 0.5. Detection quality (DQ) is the F_1_ score of this matching, segmentation quality (SQ) the mean IoU of matched nuclei, and panoptic quality (PQ) their product. Population: the 5,630 ROIs of Fig. 4 (cohorts 1–3: 2,116, 3,285 and 229), each with at least one CellViT nucleus on the reference. DQ, PQ and the no-detection blocks cover all of them; SQ covers the ROIs with at least one matched nucleus, which differ by condition: 5,293–5,537 overall and 1,950–2,092, 3,046–3,244 and 182–217 in cohorts 1–3. Cohort 1 is internal, the source of the slides used to train Pix2Pix and StainNet; cohorts 2 and 3 are external. These are agreement levels, not recovery, so no cell is bold. CIs are unadjusted; differences between rows and between conditions are descriptive.

| Stratum, WSIs | Original | Reinhard | Macenko | Vahadane | Pix2Pix | StainNet |
|---|---|---|---|---|---|---|
| *DQ: All in Fig. 4* **e***, cohorts in Supplementary Fig. 1* |  |  |  |  |  |  |
| All, 32 | 0.383<br>(0.301, 0.469) | 0.455<br>(0.371, 0.537) | 0.447<br>(0.369, 0.521) | 0.413<br>(0.347, 0.474) | 0.332<br>(0.266, 0.394) | 0.458<br>(0.376, 0.540) |
| Cohort 1, 7 | 0.542<br>(0.334, 0.723) | 0.589<br>(0.383, 0.762) | 0.494<br>(0.329, 0.667) | 0.397<br>(0.239, 0.550) | 0.410<br>(0.277, 0.527) | 0.588<br>(0.386, 0.757) |
| Cohort 2, 13 | 0.414<br>(0.310, 0.515) | 0.534<br>(0.436, 0.624) | 0.511<br>(0.391, 0.627) | 0.478<br>(0.373, 0.572) | 0.372<br>(0.267, 0.471) | 0.516<br>(0.412, 0.616) |
| Cohort 3, 12 | 0.257<br>(0.158, 0.366) | 0.291<br>(0.194, 0.395) | 0.350<br>(0.263, 0.444) | 0.351<br>(0.263, 0.439) | 0.243<br>(0.171, 0.326) | 0.320<br>(0.221, 0.426) |
| *SQ: All in Fig. 4* **e***, cohorts in Supplementary Fig. 1* |  |  |  |  |  |  |
| All, 32 | 0.739<br>(0.722, 0.755) | 0.735<br>(0.718, 0.752) | 0.732<br>(0.716, 0.748) | 0.727<br>(0.711, 0.744) | 0.650<br>(0.640, 0.659) | 0.732<br>(0.716, 0.748) |
| Cohort 1, 7 | 0.765<br>(0.731, 0.801) | 0.755<br>(0.715, 0.794) | 0.753<br>(0.723, 0.789) | 0.753<br>(0.726, 0.785) | 0.655<br>(0.638, 0.671) | 0.750<br>(0.711, 0.790) |
| Cohort 2, 13 | 0.759<br>(0.737, 0.780) | 0.756<br>(0.734, 0.777) | 0.752<br>(0.729, 0.774) | 0.743<br>(0.714, 0.768) | 0.657<br>(0.640, 0.674) | 0.750<br>(0.726, 0.772) |
| Cohort 3, 12 | 0.702<br>(0.683, 0.721) | 0.700<br>(0.683, 0.717) | 0.698<br>(0.681, 0.715) | 0.696<br>(0.678, 0.714) | 0.638<br>(0.622, 0.654) | 0.702<br>(0.687, 0.718) |
| *PQ: All in Fig. 4* **e***, cohorts in Supplementary Fig. 1* |  |  |  |  |  |  |
| All, 32 | 0.296<br>(0.230, 0.367) | 0.350<br>(0.284, 0.418) | 0.342<br>(0.281, 0.405) | 0.313<br>(0.260, 0.366) | 0.223<br>(0.179, 0.268) | 0.350<br>(0.285, 0.418) |
| Cohort 1, 7 | 0.428<br>(0.260, 0.580) | 0.460<br>(0.288, 0.610) | 0.384<br>(0.247, 0.533) | 0.308<br>(0.182, 0.439) | 0.274<br>(0.186, 0.357) | 0.455<br>(0.294, 0.598) |
| Cohort 2, 13 | 0.325<br>(0.233, 0.410) | 0.416<br>(0.331, 0.493) | 0.399<br>(0.294, 0.493) | 0.369<br>(0.283, 0.446) | 0.253<br>(0.176, 0.324) | 0.400<br>(0.310, 0.484) |
| Cohort 3, 12 | 0.188<br>(0.116, 0.265) | 0.213<br>(0.145, 0.288) | 0.255<br>(0.190, 0.326) | 0.254<br>(0.187, 0.320) | 0.161<br>(0.110, 0.217) | 0.233<br>(0.162, 0.311) |

**Supplementary Table 7:** CellViT agreement with the paired destained-restained reference by condition, overall and by cohort (continued): regions of interest (ROIs) in which CellViT detected no nuclei. Upper block: the percentage of such ROIs, estimated as in the first part from per-WSI percentages. Lower block: the number of such ROIs pooled across WSIs. These ROIs are scored as zero panoptic quality (PQ=0) in the first part and in Supplementary Table 6. A lower percentage is closer to the reference. Columns and other notes as in the first part.

| Stratum, WSIs | Original | Reinhard | Macenko | Vahadane | Pix2Pix | StainNet |
|---|---|---|---|---|---|---|
| *No-detection ROIs (%): All in Fig. 4* **b***, cohorts in Supplementary Fig. 1* |  |  |  |  |  |  |
| All, 32 | 13.2<br>(7.9, 19.0) | 6.4<br>(2.5, 10.7) | 0.6<br>(0.0, 1.6) | 1.5<br>(0.5, 2.8) | 1.8<br>(0.3, 3.8) | 3.0<br>(1.0, 5.6) |
| Cohort 1, 7 | 8.8<br>(0.3, 24.6) | 5.8<br>(0.1, 17.1) | 0.0<br>(0.0, 0.0) | 4.4<br>(1.3, 8.0) | 0.9<br>(0.1, 2.3) | 4.0<br>(0.0, 12.0) |
| Cohort 2, 13 | 8.4<br>(3.6, 13.7) | 1.2<br>(0.5, 2.0) | 0.0<br>(0.0, 0.1) | 0.1<br>(0.0, 0.3) | 2.0<br>(0.1, 5.4) | 1.0<br>(0.1, 2.5) |
| Cohort 3, 12 | 21.1<br>(11.1, 31.7) | 12.3<br>(4.6, 21.1) | 1.7<br>(0.0, 4.1) | 1.3<br>(0.0, 3.4) | 2.0<br>(0.0, 5.4) | 4.5<br>(0.5, 9.2) |
| *Pooled count of no-detection ROIs (n), printed above the bars* |  |  |  |  |  |  |
| All, 32 | 228 | 93 | 4 | 151 | 74 | 32 |
| Cohort 1, 7 | 36 | 21 | 0 | 146 | 6 | 13 |
| Cohort 2, 13 | 153 | 51 | 1 | 3 | 66 | 10 |
| Cohort 3, 12 | 39 | 21 | 3 | 2 | 2 | 9 |

**Supplementary Table 8:** Foundation-model recovery *R* overall, by colour-difference quartile and by cohort, for each encoder, with the raw distance difference as a sensitivity analysis (Fig. 5 **a** and **d**; Supplementary Fig. 2 **b**); the other encoders continue on the next pages. *R* is the log_2_ ratio of the faded Original’s cosine distance to the paired destained-restained reference to the normalised image’s distance: positive values are closer to the reference than the Original, and *−*1 means the distance doubled. Each cell gives the estimate and, below it, its 95% confidence interval (CI): the mean of per-WSI means over the contributing whole-slide images (WSIs; number after each row), each WSI weighted equally, with CIs from 2,000 bootstrap resamples of those WSIs. Population: the 5,638 regions of interest (ROIs) of Fig. 5. The quartiles are those of Supplementary Table 1 (Q1, smallest colour difference between the faded Original and its reference; Q4, largest). Cohort 1 (2,116 ROIs) is internal, the source of the slides used to train Pix2Pix and StainNet; cohorts 2 (3,293 ROIs) and 3 (229 ROIs) are external. The raw distance difference under each encoder’s All row (not plotted) is the Original’s cosine distance to the reference minus the normalised image’s, per ROI, averaged in the same way; positive values are closer to the reference than the Original. Unlike *R*, which is a ratio, it is on each encoder’s own distance scale (Supplementary Table 10), so it is compared within an encoder. Bold estimates have a CI entirely above zero; the bound printed as +0.00 lies just above zero and the one printed as *−*0.000 just below it. CIs are unadjusted; differences between rows, methods and encoders are descriptive.

| Stratum, WSIs | Reinhard | Macenko | Vahadane | Pix2Pix | StainNet |
|---|---|---|---|---|---|
| *UNI-v2: All in Fig. 5 **a**, Q1–Q4 in Fig. 5 **d**, cohorts in Supplementary Fig. 2 **b*** |  |  |  |  |  |
| All, 32 | −0.73<br>(−0.89, −0.58) | −1.09<br>(−1.21, −0.96) | −1.29<br>(−1.41, −1.15) | −0.85<br>(−1.02, −0.66) | −1.01<br>(−1.17, −0.87) |
| Raw distance difference, 32 | −0.159<br>(−0.199, −0.121) | −0.234<br>(−0.263, −0.206) | −0.295<br>(−0.325, −0.264) | −0.154<br>(−0.186, −0.122) | −0.217<br>(−0.255, −0.181) |
| Q1, 16 | −0.68<br>(−0.90, −0.46) | −1.22<br>(−1.38, −1.04) | −1.47<br>(−1.63, −1.29) | −0.94<br>(−1.18, −0.66) | −1.04<br>(−1.23, −0.85) |
| Q2, 19 | −0.67<br>(−0.85, −0.50) | −1.10<br>(−1.22, −0.98) | −1.36<br>(−1.47, −1.25) | −0.83<br>(−1.01, −0.65) | −0.96<br>(−1.10, −0.81) |
| Q3, 27 | −0.76<br>(−0.97, −0.58) | −1.20<br>(−1.44, −1.02) | −1.44<br>(−1.72, −1.24) | −0.98<br>(−1.25, −0.77) | −1.10<br>(−1.35, −0.89) |
| Q4, 32 | −0.71<br>(−0.87, −0.57) | −0.97<br>(−1.11, −0.85) | −1.15<br>(−1.29, −1.02) | −0.75<br>(−0.91, −0.59) | −0.94<br>(−1.10, −0.79) |
| Cohort 1, 7 | −0.23<br>(−0.41, −0.08) | −0.80<br>(−1.04, −0.65) | −1.03<br>(−1.37, −0.77) | −0.15<br>(−0.33, +0.00) | −0.61<br>(−0.72, −0.50) |
| Cohort 2, 13 | −0.59<br>(−0.69, −0.50) | −1.06<br>(−1.20, −0.91) | −1.29<br>(−1.44, −1.12) | −0.90<br>(−1.07, −0.72) | −0.87<br>(−1.00, −0.73) |
| Cohort 3, 12 | −1.18<br>(−1.37, −1.00) | −1.29<br>(−1.50, −1.10) | −1.43<br>(−1.65, −1.24) | −1.20<br>(−1.41, −1.02) | −1.41<br>(−1.62, −1.20) |

**Supplementary Table 8:** Foundation-model recovery *R* overall, by colour-difference quartile and by cohort (continued): Virchow and CONCH-v1.5. Rows, estimates and notes as in the first part.

| Stratum, WSIs | Reinhard | Macenko | Vahadane | Pix2Pix | StainNet |
|---|---|---|---|---|---|
| *Virchow: All in Fig. 5 **a**, Q1–Q4 in Fig. 5 **d**, cohorts in Supplementary Fig. 2 **b*** |  |  |  |  |  |
| All, 32 | −1.06<br>(−1.31, −0.85) | −1.68<br>(−1.90, −1.48) | −1.86<br>(−2.07, −1.66) | −0.95<br>(−1.17, −0.73) | −1.48<br>(−1.74, −1.23) |
| Raw distance difference, 32 | −0.115<br>(−0.134, −0.096) | −0.250<br>(−0.277, −0.224) | −0.298<br>(−0.326, −0.271) | −0.092<br>(−0.116, −0.070) | −0.196<br>(−0.223, −0.169) |
| Q1, 16 | −1.07<br>(−1.42, −0.71) | −1.71<br>(−2.03, −1.40) | −1.91<br>(−2.20, −1.62) | −1.07<br>(−1.36, −0.77) | −1.39<br>(−1.78, −1.01) |
| Q2, 19 | −1.05<br>(−1.39, −0.71) | −1.66<br>(−1.99, −1.35) | −1.90<br>(−2.21, −1.60) | −0.93<br>(−1.20, −0.64) | −1.40<br>(−1.75, −1.04) |
| Q3, 27 | −1.14<br>(−1.47, −0.84) | −1.79<br>(−2.14, −1.48) | −1.99<br>(−2.35, −1.67) | −1.10<br>(−1.46, −0.78) | −1.63<br>(−2.03, −1.27) |
| Q4, 32 | −1.02<br>(−1.25, −0.80) | −1.60<br>(−1.82, −1.38) | −1.76<br>(−1.98, −1.54) | −0.81<br>(−1.04, −0.59) | −1.45<br>(−1.70, −1.20) |
| Cohort 1, 7 | −0.30<br>(−0.47, −0.13) | −1.15<br>(−1.28, −1.01) | −1.29<br>(−1.43, −1.13) | −0.13<br>(−0.30, +0.04) | −0.82<br>(−0.94, −0.71) |
| Cohort 2, 13 | −0.86<br>(−1.05, −0.68) | −1.39<br>(−1.60, −1.21) | −1.63<br>(−1.82, −1.45) | −0.90<br>(−1.09, −0.70) | −1.13<br>(−1.39, −0.89) |
| Cohort 3, 12 | −1.73<br>(−1.97, −1.48) | −2.30<br>(−2.56, −2.03) | −2.44<br>(−2.69, −2.17) | −1.47<br>(−1.74, −1.21) | −2.25<br>(−2.53, −1.97) |
| *CONCH-v1.5: All in Fig. 5 **a**, Q1–Q4 in Fig. 5 **d**, cohorts in Supplementary Fig. 2 **b*** |  |  |  |  |  |
| All, 32 | −1.37<br>(−1.67, −1.08) | −1.72<br>(−1.93, −1.50) | −2.14<br>(−2.37, −1.90) | −0.95<br>(−1.33, −0.56) | −1.58<br>(−1.82, −1.33) |
| Raw distance difference, 32 | −0.065<br>(−0.079, −0.052) | −0.087<br>(−0.096, −0.079) | −0.133<br>(−0.146, −0.122) | −0.034<br>(−0.048, −0.020) | −0.070<br>(−0.075, −0.063) |
| Q1, 16 | −1.24<br>(−1.69, −0.81) | −1.74<br>(−2.07, −1.42) | −2.19<br>(−2.50, −1.89) | −0.81<br>(−1.35, −0.30) | −1.67<br>(−2.03, −1.35) |
| Q2, 19 | −1.35<br>(−1.76, −0.94) | −1.74<br>(−2.09, −1.39) | −2.21<br>(−2.51, −1.90) | −0.87<br>(−1.37, −0.36) | −1.62<br>(−1.98, −1.28) |
| Q3, 27 | −1.44<br>(−1.84, −1.06) | −1.79<br>(−2.11, −1.48) | −2.26<br>(−2.65, −1.94) | −1.05<br>(−1.47, −0.62) | −1.65<br>(−2.03, −1.33) |
| Q4, 32 | −1.37<br>(−1.65, −1.09) | −1.66<br>(−1.89, −1.44) | −2.04<br>(−2.29, −1.81) | −0.97<br>(−1.32, −0.61) | −1.46<br>(−1.70, −1.22) |
| Cohort 1, 7 | −0.45<br>(−0.79, −0.10) | −1.19<br>(−1.48, −0.93) | −1.63<br>(−1.98, −1.29) | **+0.44**<br>(+0.14, +0.78) | −0.84<br>(−1.06, −0.56) |
| Cohort 2, 13 | −1.11<br>(−1.30, −0.91) | −1.50<br>(−1.76, −1.24) | −1.93<br>(−2.20, −1.66) | −0.73<br>(−1.04, −0.37) | −1.43<br>(−1.73, −1.16) |
| Cohort 3, 12 | −2.19<br>(−2.50, −1.88) | −2.25<br>(−2.49, −2.03) | −2.66<br>(−2.93, −2.43) | −2.01<br>(−2.29, −1.74) | −2.16<br>(−2.45, −1.91) |

**Supplementary Table 8:** Foundation-model recovery *R* overall, by colour-difference quartile and by cohort (continued): Phikon-v2 and ResNet50. Rows, estimates and notes as in the first part.

| Stratum, WSIs | Reinhard | Macenko | Vahadane | Pix2Pix | StainNet |
|---|---|---|---|---|---|
| *Phikon-v2: All in Fig. 5 **a**, Q1–Q4 in Fig. 5 **d**, cohorts in Supplementary Fig. 2 **b*** |  |  |  |  |  |
| All, 32 | −1.34<br>(−1.61, −1.09) | −1.79<br>(−2.03, −1.55) | −1.89<br>(−2.12, −1.65) | −0.11<br>(−0.33, +0.12) | −1.63<br>(−1.85, −1.40) |
| Raw distance difference, 32 | −0.261<br>(−0.296, −0.225) | −0.431<br>(−0.461, −0.398) | −0.476<br>(−0.503, −0.445) | +0.009<br>(−0.025, +0.047) | −0.363<br>(−0.392, −0.334) |
| Q1, 16 | −1.27<br>(−1.65, −0.93) | −1.84<br>(−2.18, −1.51) | −1.94<br>(−2.27, −1.63) | −0.21<br>(−0.50, +0.10) | −1.70<br>(−2.02, −1.39) |
| Q2, 19 | −1.33<br>(−1.72, −0.95) | −1.79<br>(−2.16, −1.44) | −1.92<br>(−2.26, −1.58) | −0.12<br>(−0.41, +0.18) | −1.64<br>(−1.98, −1.31) |
| Q3, 27 | −1.34<br>(−1.65, −1.01) | −1.81<br>(−2.11, −1.51) | −1.93<br>(−2.23, −1.63) | −0.18<br>(−0.44, +0.09) | −1.68<br>(−1.96, −1.39) |
| Q4, 32 | −1.31<br>(−1.55, −1.07) | −1.71<br>(−1.95, −1.47) | −1.80<br>(−2.04, −1.57) | −0.04<br>(−0.25, +0.17) | −1.55<br>(−1.77, −1.34) |
| Cohort 1, 7 | −0.56<br>(−0.77, −0.35) | −1.12<br>(−1.30, −0.90) | −1.21<br>(−1.40, −0.97) | **+0.77**<br>(+0.58, +0.98) | −0.92<br>(−1.12, −0.72) |
| Cohort 2, 13 | −1.00<br>(−1.19, −0.82) | −1.48<br>(−1.75, −1.24) | −1.60<br>(−1.85, −1.37) | −0.06<br>(−0.30, +0.15) | −1.39<br>(−1.62, −1.17) |
| Cohort 3, 12 | −2.17<br>(−2.38, −1.99) | −2.51<br>(−2.70, −2.31) | −2.59<br>(−2.78, −2.39) | −0.68<br>(−0.86, −0.50) | −2.30<br>(−2.49, −2.10) |
| *ResNet50: All in Fig. 5 **a**, Q1–Q4 in Fig. 5 **d**, cohorts in Supplementary Fig. 2 **b*** |  |  |  |  |  |
| All, 32 | −1.73<br>(−2.13, −1.34) | −1.39<br>(−1.76, −1.03) | −1.71<br>(−2.02, −1.39) | −0.72<br>(−1.10, −0.30) | −1.50<br>(−1.79, −1.19) |
| Raw distance difference, 32 | −0.036<br>(−0.045, −0.028) | −0.026<br>(−0.032, −0.019) | −0.036<br>(−0.041, −0.030) | −0.006<br>(−0.012, −0.000) | −0.023<br>(−0.026, −0.020) |
| Q1, 16 | −1.63<br>(−2.21, −1.03) | −1.26<br>(−1.79, −0.77) | −1.73<br>(−2.14, −1.31) | −0.67<br>(−1.18, −0.18) | −1.63<br>(−2.04, −1.24) |
| Q2, 19 | −1.76<br>(−2.34, −1.20) | −1.40<br>(−1.96, −0.85) | −1.80<br>(−2.27, −1.34) | −0.69<br>(−1.26, −0.16) | −1.59<br>(−2.01, −1.21) |
| Q3, 27 | −1.82<br>(−2.32, −1.32) | −1.53<br>(−2.02, −1.03) | −1.91<br>(−2.35, −1.45) | −0.85<br>(−1.32, −0.36) | −1.68<br>(−2.02, −1.31) |
| Q4, 32 | −1.66<br>(−2.06, −1.29) | −1.39<br>(−1.75, −1.03) | −1.67<br>(−1.99, −1.35) | −0.70<br>(−1.11, −0.30) | −1.39<br>(−1.70, −1.09) |
| Cohort 1, 7 | −0.39<br>(−0.83, +0.01) | −0.33<br>(−0.76, +0.22) | −0.72<br>(−1.00, −0.30) | **+0.66**<br>(+0.33, +1.15) | −0.44<br>(−0.69, −0.18) |
| Cohort 2, 13 | −1.46<br>(−1.79, −1.16) | −1.04<br>(−1.42, −0.69) | −1.45<br>(−1.75, −1.16) | −0.44<br>(−0.81, −0.07) | −1.34<br>(−1.58, −1.10) |
| Cohort 3, 12 | −2.79<br>(−3.23, −2.34) | −2.39<br>(−2.75, −2.03) | −2.56<br>(−2.89, −2.22) | −1.83<br>(−2.15, −1.53) | −2.29<br>(−2.60, −1.98) |

**Supplementary Table 9:** Distance to the paired destained-restained reference relative to unrelated tissue, and the common-offset share of the displacement (Fig. 5 **b** and **c**). Upper block: each condition’s cosine distance to the reference as a multiple of the typical distance between unrelated regions of interest (ROIs) from different whole-slide images (WSIs), with 1.00 meaning as far as unrelated tissue (the null distances are in Supplementary Table 10). The estimate is the mean of per-WSI mean distances, each WSI weighted equally, divided by the null, and its 95% confidence interval (CI) comes from 2,000 bootstrap resamples of WSIs, each of which re-estimates the null. Lower block: the common-offset share, the percentage of a condition’s mean squared displacement from the reference that is shared by all ROIs and that one uniform correction could undo (100%, entirely shared), computed over all ROIs. It is bias-corrected, with a basic bootstrap 95% CI from 2,000 resamples of WSIs; the estimate and both bounds are clipped to 0–100%. Population: the 5,638 ROIs from 32 WSIs of Fig. 5. Neither quantity is a recovery measure, so no cell is bold. CIs are unadjusted; differences between conditions and between encoders are descriptive.

| Encoder | Original | Reinhard | Macenko | Vahadane | Pix2Pix | StainNet |
|---|---|---|---|---|---|---|
| *Distance as a multiple of the unrelated-ROI null (Fig. 5 **b**)* |  |  |  |  |  |  |
| UNI-v2 | 0.40<br>(0.35, 0.46) | 0.66<br>(0.57, 0.75) | 0.79<br>(0.70, 0.87) | 0.88<br>(0.79, 0.97) | 0.65<br>(0.59, 0.70) | 0.76<br>(0.67, 0.83) |
| Virchow | 0.36<br>(0.29, 0.43) | 0.64<br>(0.56, 0.71) | 0.97<br>(0.84, 1.10) | 1.09<br>(0.94, 1.23) | 0.58<br>(0.50, 0.66) | 0.84<br>(0.75, 0.92) |
| CONCH-v1.5 | 0.28<br>(0.22, 0.34) | 0.63<br>(0.53, 0.74) | 0.75<br>(0.65, 0.84) | 1.00<br>(0.86, 1.12) | 0.46<br>(0.41, 0.52) | 0.66<br>(0.57, 0.73) |
| Phikon-v2 | 0.48<br>(0.40, 0.57) | 1.05<br>(0.99, 1.11) | 1.42<br>(1.33, 1.50) | 1.51<br>(1.42, 1.60) | 0.46<br>(0.42, 0.51) | 1.27<br>(1.19, 1.34) |
| ResNet50 | 0.28<br>(0.21, 0.35) | 0.72<br>(0.61, 0.83) | 0.59<br>(0.50, 0.67) | 0.71<br>(0.60, 0.81) | 0.35<br>(0.30, 0.40) | 0.56<br>(0.47, 0.64) |
| *Common-offset share, % (Fig. 5 **c**)* |  |  |  |  |  |  |
| UNI-v2 | 14.8<br>(7.4, 20.1) | 20.6<br>(16.0, 24.0) | 28.4<br>(24.1, 31.6) | 29.7<br>(25.0, 32.6) | 28.9<br>(24.6, 31.9) | 33.6<br>(29.0, 37.4) |
| Virchow | 13.4<br>(4.5, 20.2) | 18.6<br>(12.6, 23.0) | 31.0<br>(26.6, 33.7) | 31.7<br>(26.7, 34.8) | 30.9<br>(24.5, 36.5) | 33.6<br>(28.2, 38.0) |
| CONCH-v1.5 | 18.1<br>(9.6, 24.7) | 28.1<br>(23.5, 31.8) | 48.4<br>(44.1, 51.9) | 51.1<br>(44.5, 54.9) | 32.9<br>(27.0, 37.4) | 59.5<br>(55.1, 63.9) |
| Phikon-v2 | 21.2<br>(14.7, 26.1) | 38.8<br>(32.7, 43.5) | 49.0<br>(45.1, 51.5) | 50.0<br>(46.1, 51.8) | 23.4<br>(16.8, 27.6) | 55.4<br>(51.5, 58.0) |
| ResNet50 | 22.6<br>(11.9, 31.6) | 28.2<br>(21.7, 33.4) | 23.2<br>(17.7, 27.1) | 31.9<br>(26.0, 36.1) | 25.1<br>(20.0, 29.1) | 49.6<br>(44.9, 53.7) |

**Supplementary Table 10:** The faded Original’s distance to its paired destained-restained reference, overall and by cohort (Supplementary Fig. 2 **a**; the All column is not plotted). Each cell gives the cosine distance between the embedding of the faded Original and that of its reference, as the mean of per-WSI means over the whole-slide images (WSIs) of the column, each WSI weighted equally, and below it the range of the per-WSI means (smallest–largest). The last column is the typical distance between unrelated regions of interest (ROIs) from different WSIs, the dashed line of Supplementary Fig. 2 **a** and the denominator of Supplementary Table 9. Population: the 5,638 ROIs of Fig. 5; cohorts 1–3 hold 7, 13 and 12 WSIs (2,116, 3,293 and 229 ROIs). Cohort 1 is internal, the source of the slides used to train Pix2Pix and StainNet; cohorts 2 and 3 are external. Distances are on each encoder’s own scale and are compared within an encoder; differences between cohorts are descriptive.

| Encoder | All, 32 | Cohort 1, 7 | Cohort 2, 13 | Cohort 3, 12 | Unrelated-ROI null |
|---|---|---|---|---|---|
| UNI-v2 | 0.247<br>0.123–0.524 | 0.332<br>0.202–0.524 | 0.218<br>0.123–0.372 | 0.228<br>0.156–0.339 | 0.613 |
| Virchow | 0.145<br>0.052–0.300 | 0.223<br>0.158–0.300 | 0.155<br>0.094–0.295 | 0.090<br>0.052–0.175 | 0.408 |
| CONCH-v1.5 | 0.052<br>0.013–0.141 | 0.082<br>0.062–0.141 | 0.057<br>0.025–0.131 | 0.030<br>0.013–0.055 | 0.186 |
| Phikon-v2 | 0.224<br>0.078–0.525 | 0.343<br>0.253–0.525 | 0.258<br>0.152–0.375 | 0.119<br>0.078–0.210 | 0.463 |
| ResNet50 | 0.023<br>0.004–0.059 | 0.043<br>0.030–0.058 | 0.024<br>0.010–0.059 | 0.011<br>0.004–0.022 | 0.083 |

**Supplementary Table 11:** Overall recovery towards the paired destained-restained reference by endpoint and method: the coordinates of the diamonds in Fig. 6. Each cell gives the estimate and, below it, its 95% confidence interval (CI) across the 32 whole-slide images (WSIs), each WSI weighted equally: the median of per-WSI medians for pixel colour and the stain vectors, and the mean of per-WSI means for representation and panoptic quality (PQ) recovery, with CIs from 2,000 bootstrap resamples of WSIs. Populations are those of the source figures: 5,638 regions of interest (ROIs) for pixel colour and representation, 5,634 for the stain vectors and 5,630 for PQ recovery. Pixel colour, the stain vectors and PQ recovery repeat the All rows of Supplementary Tables 2, 4 and 6. For representation, the recovery *R* of each encoder (Supplementary Table 8) is averaged within each WSI over the five encoders of Fig. 5, as plotted, or, as a sensitivity analysis that is not plotted, over the four pathology encoders (UNI-v2, Virchow, CONCH-v1.5 and Phikon-v2), leaving out the ImageNet-pretrained ResNet50. Each endpoint keeps its own units: pixel colour recovery *R* is the faded Original’s colour difference (Δ*E*_00_) from the reference minus the normalised image’s; *R*_H_, *R*_E_ and *R*_Sep_ are the recoveries of the H-like vector angle, the E-like vector angle and the separation magnitude, in degrees; representation *R* is the log_2_ ratio of the Original’s cosine distance to the reference to the normalised image’s distance (*−*1, the distance doubled); and PQ recovery (ΔPQ) is a method’s CellViT PQ minus the Original’s. Positive values are closer to the reference than the Original, and bold estimates have a CI entirely above zero. CIs are unadjusted; differences between methods are descriptive.

| Endpoint | Reinhard | Macenko | Vahadane | Pix2Pix | StainNet |
|---|---|---|---|---|---|
| *x axes: measures of the image* |  |  |  |  |  |
| Pixel colour *R* | −5.55<br>(−6.86, −4.57) | −3.64<br>(−4.20, −2.89) | −3.39<br>(−4.00, −2.42) | −1.55<br>(−2.94, −0.55) | +0.12<br>(−0.57, +0.30) |
| H-like vector *R*<sub>H</sub> | −26.42<br>(−46.32, −10.54) | −0.37<br>(−2.36, +7.92) | +2.54<br>(−0.31, +6.63) | +0.11<br>(−0.41, +2.06) | **+3.36**<br>(+1.60, +5.81) |
| E-like vector *R*<sub>E</sub> | −6.00<br>(−7.73, −4.81) | −8.46<br>(−9.76, −5.22) | −8.47<br>(−12.73, −5.95) | **+0.63**<br>(+0.21, +2.50) | −5.67<br>(−7.43, −2.59) |
| Separation *R*<sub>Sep</sub> | −24.54<br>(−39.39, −6.95) | −0.50<br>(−3.21, +1.61) | −9.51<br>(−12.68, −5.97) | **+1.10**<br>(+0.04, +2.85) | +0.63<br>(−4.01, +4.62) |
| Representation *R*, five encoders | −1.25<br>(−1.50, −1.00) | −1.53<br>(−1.75, −1.33) | −1.77<br>(−1.98, −1.59) | −0.72<br>(−0.96, −0.47) | −1.44<br>(−1.65, −1.23) |
| Representation *R*, four encoders | −1.13<br>(−1.36, −0.91) | −1.57<br>(−1.74, −1.40) | −1.79<br>(−1.98, −1.62) | −0.71<br>(−0.95, −0.48) | −1.42<br>(−1.63, −1.22) |
| *y axis: CellViT nucleus-segmentation agreement* |  |  |  |  |  |
| PQ recovery | **+0.053**<br>(+0.028, +0.085) | **+0.046**<br>(+0.014, +0.080) | +0.016<br>(−0.026, +0.059) | −0.073<br>(−0.113, −0.036) | **+0.054**<br>(+0.035, +0.076) |

**Supplementary Table 12:** Within-slide rank correlation between endpoints (related to Fig. 6; not plotted); continued parts, each described in its own caption, follow on the next pages. Within each whole-slide image (WSI), the normalisation methods are ranked by their recovery on each of two endpoints, and the two rankings are compared by Spearman’s rank correlation *ρ* (+1, the same order; *−*1, the opposite order); the WSIs are the replicates. The columns give the numbers of WSIs with a positive and with a negative correlation (a WSI with *ρ* = 0 counts in neither) and the exact two-sided sign test on them, the median of the per-WSI correlations, and their mean with, below it, its 95% confidence interval (CI) from 2,000 bootstrap resamples of WSIs. Over five methods a per-WSI correlation moves in steps of 0.1, over four in steps of 0.2. Endpoints: pixel colour (Δ*E*_00_ recovery), the H-like and E-like stain-vector recoveries, the separation recovery, representation recovery averaged over the five encoders and CellViT nucleus-segmentation agreement (recovery of panoptic quality), on the populations of Supplementary Table 11; all 32 WSIs unless a block says otherwise. The pairs of measures of the image are a positive control: they show whether the statistic detects concordance where it is present. The value printed as *−*0.00 lies just below zero. No cell is bold; tests and CIs are unadjusted, and differences between pairs are descriptive.

| Pair | WSIs +/− | Sign test *p* | Median *ρ* | Mean *ρ* |
|---|---|---|---|---|
| *All five methods: measure of the image vs measure of the image* |  |  |  |  |
| Pixel colour vs H-like vector | 29/3 | <0.001 | +0.50 | +0.42<br>(+0.26, +0.57) |
| Pixel colour vs E-like vector | 24/8 | 0.007 | +0.25 | +0.17<br>(−0.03, +0.36) |
| Pixel colour vs separation | 21/9 | 0.043 | +0.40 | +0.31<br>(+0.13, +0.48) |
| Pixel colour vs representation | 19/11 | 0.20 | +0.10 | +0.05<br>(−0.13, +0.22) |
| H-like vector vs E-like vector | 16/16 | 1.00 | 0.00 | −0.06<br>(−0.24, +0.14) |
| H-like vector vs separation | 24/6 | 0.001 | +0.30 | +0.25<br>(+0.09, +0.39) |
| H-like vector vs representation | 8/24 | 0.007 | −0.30 | −0.28<br>(−0.43, −0.12) |
| E-like vector vs separation | 23/5 | <0.001 | +0.45 | +0.37<br>(+0.25, +0.50) |
| E-like vector vs representation | 30/1 | <0.001 | +0.60 | +0.54<br>(+0.42, +0.65) |
| Separation vs representation | 26/5 | <0.001 | +0.40 | +0.33<br>(+0.22, +0.45) |
| *All five methods: measure of the image vs CellViT* |  |  |  |  |
| Pixel colour vs CellViT | 13/15 | 0.85 | 0.00 | +0.03<br>(−0.10, +0.17) |
| H-like vector vs CellViT | 15/17 | 0.86 | −0.10 | +0.04<br>(−0.14, +0.23) |
| E-like vector vs CellViT | 5/27 | <0.001 | −0.30 | −0.32<br>(−0.44, −0.18) |
| Separation vs CellViT | 5/25 | <0.001 | −0.30 | −0.18<br>(−0.31, −0.04) |
| Representation vs CellViT | 5/25 | <0.001 | −0.40 | −0.38<br>(−0.53, −0.21) |

**Supplementary Table 12:** Within-slide rank correlation between endpoints (continued): one method left out, measure of the image vs CellViT. Each column removes the named method and repeats the analysis on the other four methods over the 32 WSIs; each cell gives the median *ρ* and the numbers of WSIs with a positive and with a negative correlation, and below them the exact sign-test *p* (the mean *ρ* is not given for this part). No cell is bold; tests are unadjusted, and differences between methods are descriptive.

|  | Method left out |  |  |  |  |
| Measure of the image | Reinhard | Macenko | Vahadane | Pix2Pix | StainNet |
|---|---|---|---|---|---|
| *One method left out (four methods): measure of the image vs CellViT* |  |  |  |  |  |
| Pixel colour | +0.10, 16/13<br>*p* = 0.71 | 0.00, 15/5<br>*p* = 0.041 | 0.00, 12/8<br>*p* = 0.50 | +0.20, 19/10<br>*p* = 0.14 | −0.20, 12/18<br>*p* = 0.36 |
| H-like vector | +0.10, 16/12<br>*p* = 0.57 | 0.00, 13/11<br>*p* = 0.84 | 0.00, 14/10<br>*p* = 0.54 | 0.00, 15/14<br>*p* = 1.00 | −0.40, 11/21<br>*p* = 0.11 |
| E-like vector | −0.40, 3/27<br>*p* < 0.001 | −0.40, 5/27<br>*p* < 0.001 | −0.40, 5/26<br>*p* < 0.001 | 0.00, 15/14<br>*p* = 1.00 | −0.40, 6/23<br>*p* = 0.002 |
| Separation | −0.40, 7/23<br>*p* = 0.005 | −0.40, 6/24<br>*p* = 0.001 | −0.40, 7/21<br>*p* = 0.013 | +0.20, 18/11<br>*p* = 0.26 | −0.40, 6/25<br>*p* < 0.001 |
| Representation | −0.40, 4/28<br>*p* < 0.001 | −0.40, 5/27<br>*p* < 0.001 | −0.80, 2/30<br>*p* < 0.001 | +0.20, 17/13<br>*p* = 0.58 | −0.40, 5/27<br>*p* < 0.001 |

**Supplementary Table 12:** Within-slide rank correlation between endpoints (continued): with Pix2Pix left out, pairs of measures of the image (positive control); with all five methods, representation from single encoders and from the mean of the four pathology encoders, each against CellViT agreement. Columns and notes as in the first part.

| Pair | WSIs +/− | Sign test *p* | Median *ρ* | Mean *ρ* |
|---|---|---|---|---|
| *Pix2Pix left out (four methods): measure of the image vs measure of the image* |  |  |  |  |
| Pixel colour vs H-like vector | 29/3 | <0.001 | +0.60 | +0.52<br>(+0.36, +0.66) |
| Pixel colour vs E-like vector | 18/11 | 0.26 | +0.20 | +0.09<br>(−0.11, +0.28) |
| Pixel colour vs separation | 22/6 | 0.004 | +0.40 | +0.39<br>(+0.21, +0.58) |
| Pixel colour vs representation | 15/16 | 1.00 | −0.10 | −0.09<br>(−0.25, +0.05) |
| H-like vector vs E-like vector | 11/17 | 0.34 | −0.20 | −0.11<br>(−0.28, +0.08) |
| H-like vector vs separation | 21/8 | 0.024 | +0.30 | +0.20<br>(+0.02, +0.36) |
| H-like vector vs representation | 5/24 | <0.001 | −0.40 | −0.44<br>(−0.59, −0.30) |
| E-like vector vs separation | 22/9 | 0.029 | +0.40 | +0.22<br>(+0.03, +0.41) |
| E-like vector vs representation | 22/8 | 0.016 | +0.30 | +0.25<br>(+0.08, +0.42) |
| Separation vs representation | 17/14 | 0.72 | +0.20 | +0.08<br>(−0.07, +0.22) |
| *All five methods: representation from one encoder or the pathology-encoder mean vs CellViT* |  |  |  |  |
| UNI-v2 | 14/16 | 0.86 | −0.05 | −0.13<br>(−0.32, +0.06) |
| Virchow | 8/21 | 0.024 | −0.20 | −0.29<br>(−0.47, −0.09) |
| CONCH-v1.5 | 8/23 | 0.011 | −0.35 | −0.26<br>(−0.42, −0.08) |
| Phikon-v2 | 4/26 | <0.001 | −0.35 | −0.40<br>(−0.56, −0.23) |
| ResNet50 | 5/26 | <0.001 | −0.35 | −0.28<br>(−0.39, −0.17) |
| Mean of the four pathology encoders | 6/25 | <0.001 | −0.40 | −0.38<br>(−0.57, −0.21) |

**Supplementary Table 12:** Within-slide rank correlation between endpoints (continued): WSIs with at least 10 and at least 100 regions of interest (ROIs). Columns and notes as in the first part.

| Pair | WSIs +/− | Sign test *p* | Median *ρ* | Mean *ρ* |
|---|---|---|---|---|
| *All five methods, the 27 WSIs with at least 10 ROIs: measure of the image vs CellViT* |  |  |  |  |
| Pixel colour vs CellViT | 11/12 | 1.00 | 0.00 | +0.03<br>(−0.12, +0.18) |
| H-like vector vs CellViT | 12/15 | 0.70 | −0.10 | −0.00<br>(−0.19, +0.18) |
| E-like vector vs CellViT | 3/24 | <0.001 | −0.30 | −0.35<br>(−0.48, −0.20) |
| Separation vs CellViT | 3/23 | <0.001 | −0.30 | −0.22<br>(−0.34, −0.09) |
| Representation vs CellViT | 4/21 | <0.001 | −0.30 | −0.36<br>(−0.54, −0.18) |
| *All five methods, the 13 WSIs with at least 100 ROIs: measure of the image vs CellViT* |  |  |  |  |
| Pixel colour vs CellViT | 6/5 | 1.00 | 0.00 | −0.05<br>(−0.29, +0.18) |
| H-like vector vs CellViT | 4/9 | 0.27 | −0.10 | −0.17<br>(−0.41, +0.09) |
| E-like vector vs CellViT | 2/11 | 0.022 | −0.30 | −0.22<br>(−0.43, +0.02) |
| Separation vs CellViT | 0/12 | <0.001 | −0.30 | −0.29<br>(−0.42, −0.18) |
| Representation vs CellViT | 2/9 | 0.065 | −0.30 | −0.15<br>(−0.33, +0.04) |

**Supplementary Table 13:** Staining year and the colour difference between the faded Original and its reference in cohorts 1 and 3 (not plotted). Each row gives the number of whole-slide images (WSIs); the median staining year and, below it, the range (earliest–latest); and the median over WSIs of *S*, the colour difference (Δ*E*_00_) between the faded Original and the paired destained-restained reference, each WSI summarised by the median over its regions of interest (ROIs), with the 25th–75th percentiles of the WSIs below it. Population: all ROIs of the 72 cohort-1 WSIs (training, validation and test sets) and of the 12 cohort-3 WSIs that meet the black-pixel and tissue rules (Methods). The last column gives the Spearman correlation between staining year and *S* over WSIs, negative when slides stained longer ago differ more from their reference, and below it the 95% confidence interval (CI) from 2,000 bootstrap resamples of WSIs, drawn within tumour types in cohort 1; for cohort 1, the correlation is pooled within tumour types. Other: two chondromyxoid fibromas, a desmoid fibromatosis, an adenocarcinoma and a carcinoma; no correlation is given for this mixed row (–). No cell is bold; CIs are unadjusted, and differences between rows are descriptive.

| Stratum | WSIs | Staining year | *S* | Spearman correlation |
|---|---|---|---|---|
| Cohort 1 | 72 | 2009<br>1995–2023 | 8.40<br>6.25–10.48 | −0.43<br>(−0.64, −0.22) |
| Cohort 3 | 12 | 2002<br>2000–2012 | 8.26<br>7.26–8.95 | +0.22<br>(−0.55, +0.84) |
| *Cohort 1 by tumour type* |  |  |  |  |
| Liposarcoma | 28 | 2009<br>2002–2023 | 6.46<br>5.03–7.82 | −0.61<br>(−0.84, −0.26) |
| Chordoma | 20 | 2013<br>1995–2021 | 11.12<br>9.44–12.67 | −0.51<br>(−0.82, −0.08) |
| Acral fibromyxoma | 12 | 2008<br>1998–2019 | 9.66<br>8.47–10.47 | −0.22<br>(−0.79, +0.47) |
| Pleomorphic rhabdomyosarcoma | 7 | 2007<br>2003–2017 | 9.01<br>5.30–9.22 | −0.49<br>(−1.00, +0.50) |
| Other | 5 | 2001<br>1999–2014 | 9.90<br>8.70–12.17 | – |

